# Cell morphology predicts sensitivity to apoptosis following RAS inhibition in pancreatic cancer cells

**DOI:** 10.64898/2026.12.02.770736

**Authors:** Victoria H. Hart, Isabella J. Davis, Stuart Lacy, Laura Wiggins, Helen K. Matthews

## Abstract

RAS inhibitors promise to revolutionise treatment for pancreatic ductal adenocarcinoma (PDAC) by directly targeting mutated KRAS, the disease’s key oncogenic driver. However, intrinsic and acquired resistance limit their clinical efficacy. In this study, we use time-lapse microscopy to track PDAC cells following RAS inhibition and unpick the mechanisms controlling cell-fate decision-making at the single-cell level. Automated morphological phenotyping identified subpopulations of cells with distinct morphologies that were more likely to undergo apoptosis in response to either mutation-specific KRAS inhibitors or the pan-RAS-targeting agent, daraxonrasib. Apoptosis-sensitive cells were rounder in shape with low adhesion and high acto-myosin contractility and displayed a lower threshold for apoptotic machinery activation following RAS inhibition. Crucially, we find that manipulating cell shape alters cell fates, shifting the balance between cell death and survival response to RAS inhibition. Inhibiting contractility and promoting cell spreading decreases apoptosis following RAS inhibition, while forcing cells to adopt a rounded morphology by plating in low-adhesion conditions or in 3D sensitises cells. Our findings reveal a direct link between cell shape and response to RAS inhibition and highlight the potential of cell morphology and contractility markers as predictors of intrinsic resistance to RAS inhibition in pancreatic cancer.

## Introduction

KRAS mutations are a defining feature of pancreatic ductal adenocarcinoma (PDAC), occurring in >90% of PDAC tumours ^1^. The effect of oncogenic KRAS is widespread, with its activation promoting proliferation, invasion, and metastasis ^2^, as well as changing cell shape and cytoskeletal organisation ^3^, through its downstream signalling pathways such as the MAPK/ERK and the PI3K/AKT pathways^4^. Because KRAS is so extensively implicated in PDAC, developing effective and durable RAS inhibition is critical to improving prognosis, which currently relies on chemotherapy and surgery alone ^5^.

Recent breakthroughs in the development of RAS inhibitors mean that targeting RAS in PDAC patients is emerging as an effective new therapeutic strategy ^6, 7^. Initial success with mutation-specific KRAS^G12C^ inhibitors, sotorasib and adagrasib, in non-small-cell lung cancer has not extended to PDAC due to the low KRAS^G12C^ mutational frequency in these patients ^8–10^. Subsequently, the KRAS^G12D^ inhibitor MRTX1133 offered the promise of greater clinical success by targeting the most common mutation in PDAC ^11, 12^, but failed to progress through phase I clinical trials due to poor bioavailability ^13^. However, the recent development of broad-spectrum RAS(ON) inhibitors, which inhibit GTP-bound RAS proteins across all isoforms and mutations and so may be given to all patients irrespective of mutational status, is showing clinical promise ^14^. One such compound, daraxonrasib, has been shown to double the survival time of metastatic PDAC patients compared to chemotherapy alone ^15^. Nevertheless, there is significant heterogeneity in patient response to daraxonrasib, with only around 30% of patients achieving an objective response ^15^ and resistance to RAS inhibition is reported to develop in most patients ^16^. Consequently, there is an urgent need to unpick the mechanisms that underlie this heterogeneous response in PDAC cells, particularly at the single-cell level.

As RAS signalling promotes both cell survival and proliferation, inhibition would be expected to lead to significant cell death as well as growth and cell cycle arrest. Indeed, RAS inhibition induces an increase in apoptotic markers and a decrease in cell cycle markers in PDAC mouse model cells ^17^. In patients, for the best chance of sustained tumour regression, RAS inhibition would ideally lead to death of the cancer cells, rather than cell cycle arrest, which leaves open the potential for resistant subpopulations to reestablish. In line with this, pushing cells toward a cell death fate by co-treatment with pro-apoptotic compounds can enhance the efficacy of KRAS inhibitors *in vivo* ^18^.

Here, we use time-lapse microscopy to follow single PDAC cell fates following RAS inhibition. Using a machine learning-based phenotypic classification tool, we identify cell morphology as a key predictor of the initial apoptosis/survival decision following RAS inhibition. We identify a sub-population of rounded cells with low adhesion and high contractility that are more likely to undergo apoptosis in response to RAS inhibition due to a differential activation threshold of apoptotic machinery. Finally, we show that experimentally manipulating cell shape can change sensitivity to RAS inhibition, revealing cell shape and contractility markers as potential predictors of response to RAS inhibition.

## Results

### PDAC cells exhibit a heterogeneous response to RAS inhibition

To investigate how PDAC cells respond to RAS inhibition, we challenged two cell lines, PANC-1 and Mia-PaCa-2, which harbour KRAS^G12D^ and KRAS^G12C^ mutations, respectively, with three inhibitors with different mechanisms of action: MRTX1133 (PANC-1 only) a KRAS^G12D^ mutation-specific inhibitor ^13^, adagrasib (Mia-PaCa-2 only) a KRAS^G12C^ mutant-specific inhibitor ^9^, and the pan-RAS(on) inhibitor daraxonrasib (both cell lines) ^14^. All inhibitors robustly suppressed ERK signalling (Fig. 1A & B) and led to a dose-dependent decrease in cell number after 72 hours of treatment (Fig. 1C & D).

**Figure 1:**
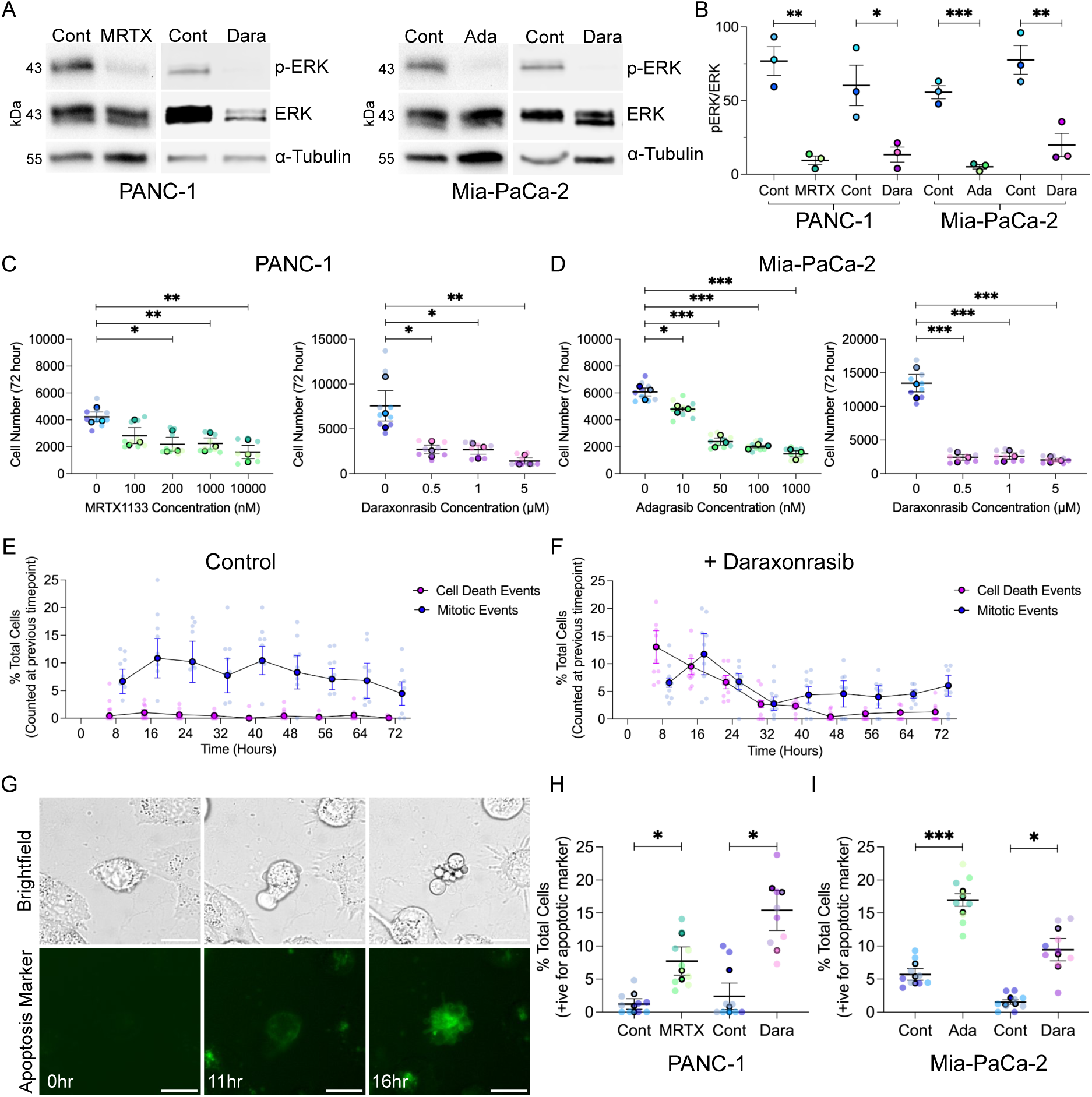
PDAC cells exhibit a heterogeneous response to RAS inhibition. **(A)** Western blots showing levels of phosphorylated (active) ERK1/2 and total ERK1/2, and α-tubulin in PANC-1 and Mia-PaCa-2 cells. Cells were treated with 200nM MRTX1133, 100nM adagrasib, or 1μM daraxonrasib for 16 hours. **(B)** Quantification of the ratio of pERK/ERK normalised to α-tubulin expression. **(C)** PANC-1 cell number after 72 hours of RAS inhibition with MRTX1133 and daraxonrasib. **(D)** Mia-PaCa-2 cell number after 72 hours of RAS inhibition with adagrasib and daraxonrasib. **(E)** Timeline of cell death and mitotic events as % of total cell number in PANC-1 cells over 72 hours by brightfield time-lapse microscopy following the addition of a DMSO vehicle control (N > 280 per biological replicate). **(F)** Timeline of cell death and mitotic events as % of total cell number in PANC-1 cells over 72 hours by brightfield time-lapse microscopy following the addition of 1μM daraxonrasib (N > 230 per biological replicate). **(G)** Representative images of a dying cell labelled with Apotracker™ Green (labelled as ‘apoptosis marker’). Time-lapse images were taken every 5 minutes for 16 hours (scale bar 20μm). **(H)** Quantification of the number of PANC-1 cells positive for Apotracker™ Green over 16 hours of 200nM MRTX1133 or 1μM daraxonrasib treatment. **(I)** Quantification of the number of Mia-PaCa-2 cells positive for Apotracker™ Green over 16 hours of 100nM adagrasib or 1μM daraxonrasib treatment. For all experiments, three independent replicates are shown with the mean ± SEM. *p<0.05, **p<0.01, ****p<0.0001. (B, J and K) unpaired t-test Welch’s correction, (C, D, E, F) one-way ANOVA, Dunn’s multiple comparisons.

To distinguish whether the decrease in cell number was a product of cell death or cell cycle arrest, we used time-lapse brightfield microscopy to follow the fate of individual cells after RAS inhibition over 72 hours. Quantifying cell death and mitotic events revealed surprising heterogeneity in response to RAS inhibition (Fig. 1F). In control cells, apoptotic events were minimal, and the mitotic rate was maintained steady at around 10% (Fig. 1E).

In contrast, RAS-inhibited cells exhibited an initial peak in cell death events at 8 hours, which then steadily declined, whereas cell divisions peaked at 16 hours and then steadily declined, with a decrease in cell divisions from 16-24 hours (Fig. 1F). Nevertheless, some cells could still be observed dividing following 72 hours of treatment.

Consistent with these data, cell cycle analysis via flow cytometry revealed a moderate increase in cells in G0/G1 following 16 hours of RAS inhibition (Supplementary Fig. 1A-D), with 50-80% of cells expressing markers of cell cycle arrest at 72 hours (Supplementary Fig. 1E-H). This suggests that individual cells can respond differently to RAS inhibition, with some cells dying, others undergoing cell cycle arrest and some continuing to proliferate.

To accurately quantify apoptosis, we imaged cells with a fluorescent marker of apoptosis that detects externalised phosphatidylserine (PS) residues (Fig. 1G), focusing on the first 16 hours of treatment, when cell death was highest (Fig. 1F). In both cell lines, RAS inhibition significantly increased apoptosis, with up to 23% of total cells dying (Fig. 1H & I). However, the majority of cells survive, indicating a cell-specific sensitivity to cell death in response to RAS inhibition that is as yet unexplained.

### Cell morphology predicts response to RAS inhibition

As pancreatic cancer cell lines, including PANC-1 and Mia-PaCa-2, exhibit significant cell shape heterogeneity ^19–21^, we asked whether response to RAS inhibition correlated with cell morphology. To quantify the morphological diversity in control conditions, brightfield time-lapse images were segmented and tracked, and morphology was classified using the CellPhePy automated cell phenotyping pipeline ^22, 23^ (Fig. 2A). The optimal number of morphological clusters among control cells was determined using the elbow method, based on the within-cluster sum of squares (WCSS) calculated for cluster numbers ranging from 1 to 10, followed by visual confirmation (Supplementary Fig. 2A & B). In both cell lines, cells were optimally clustered into three distinct morphological phenotypes, characterised by differences in cell shape, texture, movement and size. Texture features, which measure the distribution of pixel intensities within cell interiors, were the main drivers of cluster separation in both cell lines and showed the greatest differences between clusters (Fig. 2B, Supplementary Fig. 2C-F).

**Figure 2:**
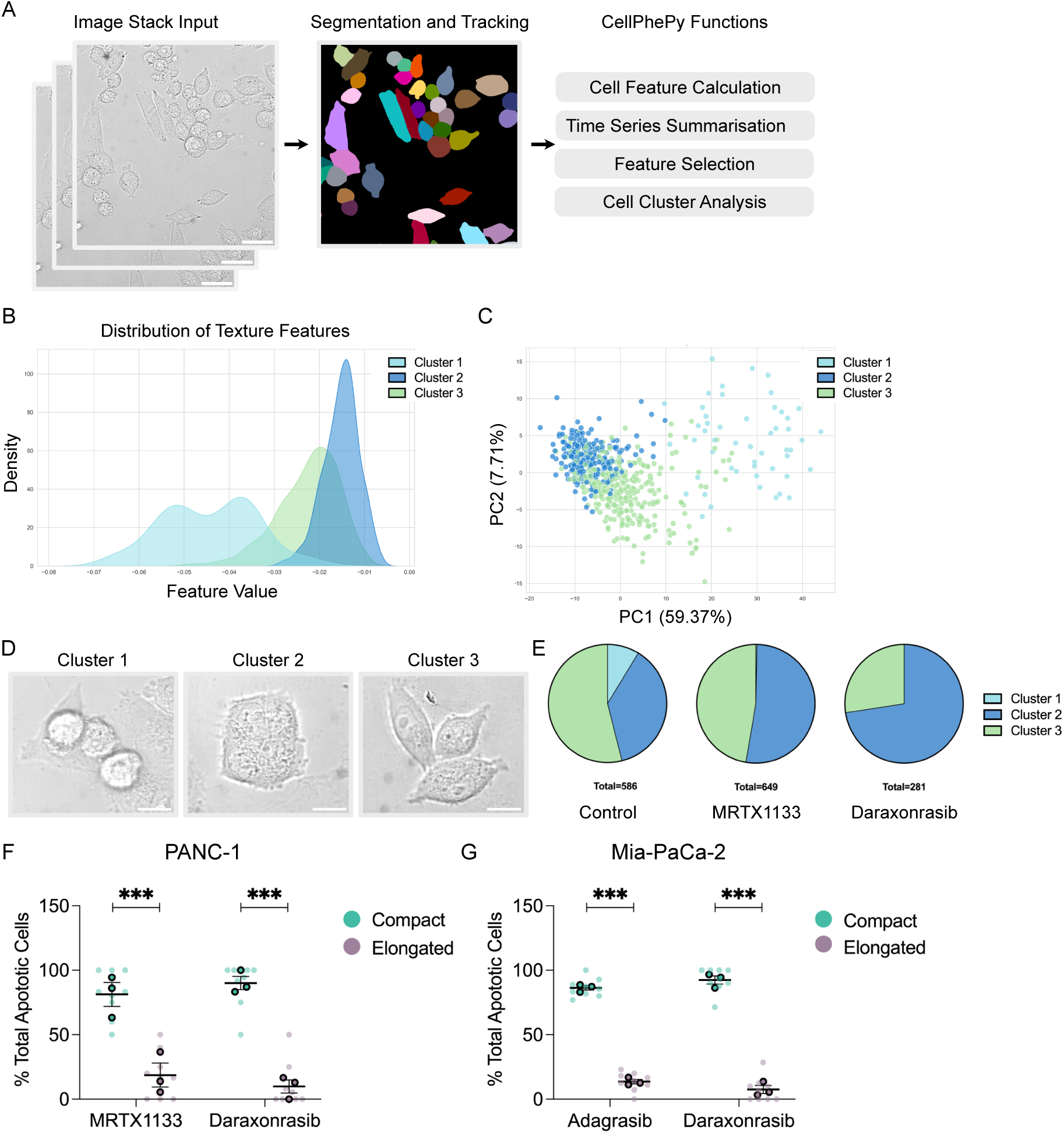
Cell morphology predicts response to RAS inhibition. **(A)** Schematic of the processing of brightfield time-lapse microscopic image series with segmentation, tracking, and utilisation of the CellPhePy pipeline. We calculated cell features, applied them across the time series, and clustered them into defined subpopulations. A representative brightfield image and corresponding segmented mask are shown (scale bar 100μm). **(B)** Kernel plot of the top three texture features compared between clusters to visualise the distribution of values within each cluster. **(C)** PCA score plots after optimised feature selection. Separation along positive PC1 was driven predominantly by grey-level co-occurrence texture features, particularly angular second moment (ASM), sum entropy and entropy, reflecting differences in the spatial organisation of intracellular pixel intensities. In contrast, cluster 2 cells (37.4%) were larger and exhibited a more complex, granular internal texture, occupying predominantly negative PC1 values. Cluster 3 cells (53.9%) displayed elongated, irregular morphologies with moderate internal homogeneity and occupied an intermediate position along PC1. These features are available in Supplementary Table 1. **(D)** Representative examples of cells from each cluster (scale bar 25μm). **(E)** Proportions of cells in each cluster. Control population: cluster 1 (8.703%), with a larger proportion of cluster 2 (37.372%) and 3 (53.924%). With 200nM MRTX1133 treatment for 16 hours: cluster 1 was nearly eradicated (0.308%), with nearly equal cluster 2 and 3 populations (47.304% and 52.388%, respectively). With 1μM daraxonrasib treatment for 16 hours: cluster 1 is completely eradicated, and cluster 3 is reduced (27.402%), leaving a higher proportion of cells as cluster 2 (72.598%) (cells combined from three biological replicates). **(F)** PANC-1 cells undergoing apoptosis throughout 16 time-lapse experiments with either 200nM MRTX1133 or 1μM daraxonrasib were classified as compact or elongated, as described in Supplementary Figure 4. The percentage of apoptotic cells was calculated as the number of apoptotic cells of each phenotype divided by the total number of cells at the beginning of the experiment. **(G)** The percentage of Mia-PaCa-2 cells undergoing apoptosis throughout 16 time-lapse experiments, treated with either 100nM adagrasib or 1μM daraxonrasib, defined as compact or elongated. For all experiments, three independent replicates are shown with the mean ± SEM. *p<0.05, **p<0.01, ****p<0.0001, (F & G) two-way ANOVA, Šídák multiple comparisons test.

In PANC-1 cells, cluster analysis revealed three distinct cellular morphologies (Fig. 2C & D). Cluster 1 cells (8.7%) were compact and rounded, exhibiting relatively uniform internal morphology. Cluster 2 cells (37.4%) are larger and have a highly complex internal texture, and cluster 3 cells (53.9%) are elongated with moderate internal homogeneity. When challenged with MRTX113, cluster 1 was nearly eradicated (0.3%), with nearly equal cluster 2 and 3 populations remaining (47.3% and 52.4%, respectively). With daraxonrasib, cluster 1 is completely eradicated, and cluster 3 is reduced (27.4%), leaving a higher proportion of cells as cluster 2 (72.6%) (Fig. 2E).

Mia-PaCa-2 cells displayed similar morphological diversity to PANC-1, with cells clustering into three groups, but with a higher proportion of rounded, cluster 1 cells (Supplementary Fig. 2D & F, Supplementary Table 2). 57.8% of cells were rounded and fell into cluster 1, with 16.4% and 25.8% in clusters 2 and 3, respectively (Supplementary Fig. 3A-D). As with PANC-1, daraxonrasib reduced the proportion of cells in cluster 1 (from 57.8% to 34%), although adagrasib had a milder effect on cell shape distribution (Supplementary Fig. 3E).

Overall, these data demonstrate there is a population-wide shift in PDAC cell morphology following RAS inhibition. Further, the decrease in cluster 1 cells suggests that this specific population is lost following RAS inhibition.

### A subset of rounded cells is more likely to die following RAS inhibition

To explore the reduction in cluster 1 cells after RAS inhibition, we quantified the morphology of dying cells in live-cell time-lapse experiments. To ensure cell rounding during apoptosis did not bias results, morphology classifiers were assigned at the first frame of the time-lapse to establish the correlation between pre-treatment morphology and cell fate.

Due to the significant overlap between clusters 2 and 3 in Mia-PaCa-2 cells, and to adapt cell classification to a fixed time point, cells were classified as either ’compact’ or ’elongated’ according to the cell shape features detailed in Supplementary Fig. 4A-D. Cells classified as ‘compact’ (equivalent to cluster 1) represented the bulk of cells dying after RAS inhibition (Fig. 2F & G). For PANC-1 cells, compact cells represented 81% and 90% of cells dying after MRTX1133 and daraxonrasib treatment, respectively. For Mia-PaCa-2 cells, 86% and 92% of dying cells were classed as compact after adagrasib and daraxonrasib, respectively. This pattern was consistent in both cell lines and with all the RAS inhibitors, indicating a cell-morphology-specific sensitivity to apoptosis induced by RAS inhibition, and not a RAS mutation-specific effect ^21^.

Compact/cluster 1 cells phenotypically resemble amoeboid-type cells, which are characterised by high acto-myosin contractility, low substrate adhesion and frequent membrane blebbing ^24, 25^. Along with a rounded shape, compact cells exhibited membrane blebbing and cortical localisation of the contractility marker phospho-myosin light chain II (p-MLC2) and the membrane cross-linking marker phospho-ezrin/radixin/moesin (p-ERM) (Fig. 3A & B). In other cell types, amoeboid-like morphology can be induced by low adhesion conditions ^26^, but in PANC-1 and Mia-PaCa-2 cells, a stable subset of cells exhibits this morphology in adhesive conditions (Fig. 2C, Supplementary Fig. 3C). These compact cells appear to result from cell shape plasticity rather than genetic variation, as single elongated or compact cells give rise to a mixed population after several generations (Supplementary Fig. 4E-G).

**Figure 3:**
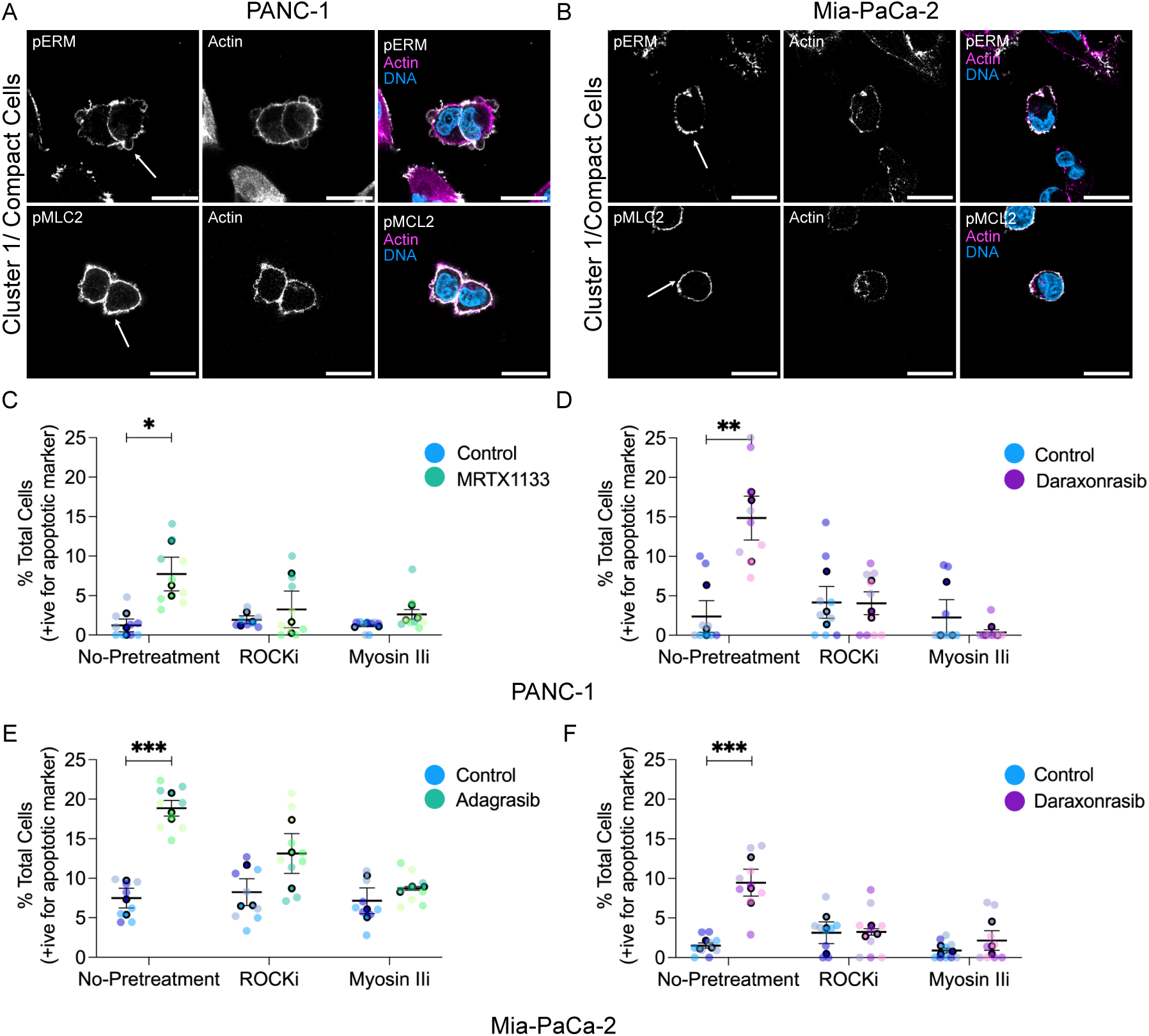
A subset of rounded cells is more likely to die following RAS inhibition. **(A)** Immunostaining of compact PANC-1 cells showing pERM or pMCL2, with DNA (DAPI) and actin (Phalloidin) (scale bar 20μm, white arrows indicate membrane blebs). **(B)** Immunostaining of compact Mia-PaCa-2 cells showing pERM or pMCL2, with DNA (DAPI) and actin (Phalloidin) (scale bar 20μm, white arrows indicate membrane blebs). **(C)** Percentage of apoptotic PANC-1 cells visualised by time-lapse microscopy with Apotracker™ Green, over 16 hours of treatment with and without 200nM MRTX1133. Cells had either no pre-treatment or were pre-treated for six hours with either 5μM H-1152 (ROCKi) or 10μM blebbistatin (Myosin IIi). **(D)** Percentage of apoptotic PANC-1 cells visualised by time-lapse microscopy with Apotracker™ Green, over 16 hours of treatment with and without μM daraxonrasib. Cells either had no pre-treatment or were pre-treated for six hours with either 5μM H-1152 (ROCKi) or 10μM blebbistatin (Myosin IIi). **(E)** Percentage of apoptotic Mia-PaCA-2 cells visualised by time-lapse microscopy with Apotracker™ Green, over 16 hours of treatment with and without 200nM MRTX1133. Cells had either no pre-treatment or were pre-treated for six hours with either 5μM H-1152 (ROCKi) or 10μM blebbistatin (Myosin IIi). **(F)** Percentage of apoptotic Mia-PaCa-2 cells visualised by time-lapse microscopy with Apotracker™ Green, over 16 hours of treatment with and without μM daraxonrasib. Cells had either no pre-treatment or were pre-treated for six hours with either 5μM H-1152 (ROCKi) or 10μM blebbistatin (Myosin IIi). For all experiments, three independent replicates are shown with the mean ± SEM. *p<0.05, **p<0.01, ****p<0.0001, two-way ANOVA, Šídák multiple comparisons test.

To confirm that these highly contractile, compact cells were more sensitive to apoptosis, we blocked acto-myosin contractility using a six-hour pre-treatment with inhibitors of ROCK and myosin II. This altered the phenotype of the cell population, inducing compact cells to become elongated (Supplementary Fig. 4H-K) ^27^. Inhibiting contractility abolished the increase in apoptosis in response to RAS inhibition, confirming that the apoptotic response was mostly confined to the compact cells (Fig. 3C-F).

### An altered apoptosis threshold increases the likelihood of cell death in rounded cells

To explore the mechanisms of apoptosis sensitivity in the compact cells, we segregated them by performing a physical shake-off method ^28^, taking advantage of the low substrate adhesion of this population. Low-adhesion, compact cells were collected from suspension and compared to higher-adhesion cells that remained behind (Fig. 4A). Segregation was confirmed using p-ERM expression, which is enriched in low-adherence cells (Supplementary Fig. 5A & B). We then compared the transcriptome in suspension and adherent populations of PANC-1 cells with and without MRTX1133, focusing on the genes involved in the apoptotic pathway (Fig. 4B). This revealed differential expression of multiple apoptotic regulators. Two key anti-apoptotic factors, the cellular inhibitor of apoptosis 1 (cIAP1/BIRC2) ^29^ and Bcl-2 ^30^, had a higher expression level in control suspension cells, which dropped to a greater extent after RAS inhibition compared to the adherent population (Fig. 4B).

**Figure 4:**
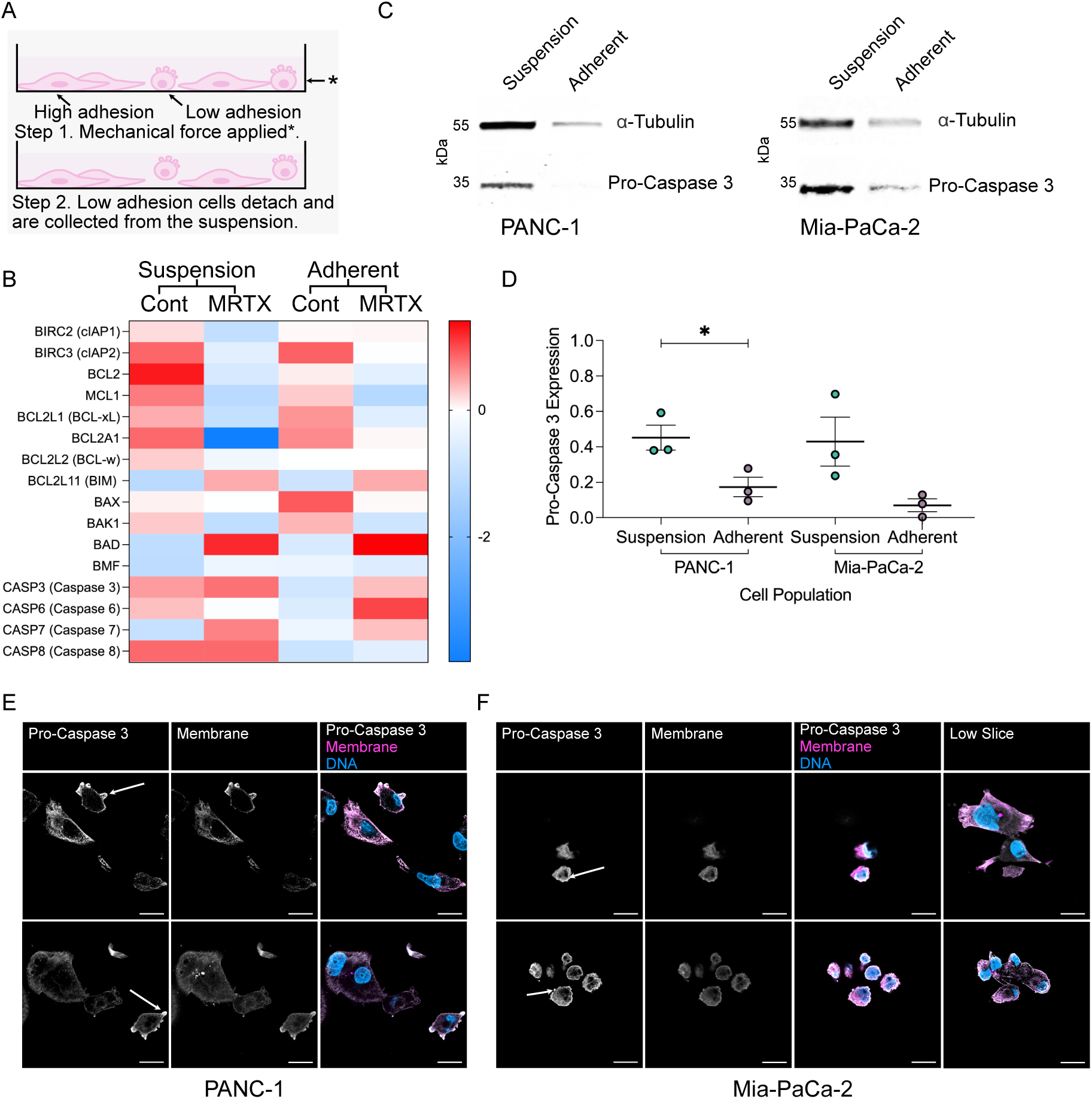
An altered apoptosis threshold increases the likelihood of cell death in rounded cells. **(A)** Schematic detailing the physical shake-off method used to separate the compact and elongated cells based on differential adhesion. **(B)** Heatmap representing RNA-sequencing data showing differentially expressed genes in the apoptotic pathway in PANC-1 cells, after the separation of suspension cells from adherent cells. Cells were treated for 16 hours with 200nM MRTX1133. **(C)** Representative western blot showing pro-caspase 3 expression and α-tubulin in suspension and adherent PANC-1 and Mia-PaCa-2 cells. **(D)** Quantification of pro-caspase 3 expression levels in (C) normalised to α-tubulin expression. **(E)** Immunofluorescent staining of pro-caspase 3, cell membrane (CellMask™ Green) and DNA (DAPI) in PANC-1 cells (scale bar 20μm). **(F)** Immunofluorescent staining of pro-caspase 3, cell membrane (CellMask™ Green) and DNA (DAPI) in Mia-PaCa-2 cells (scale bar 20μm). For all experiments, three independent replicates are shown with the mean ± SEM. *p<0.05, **p<0.01, ****p<0.0001, unpaired t-test Welch’s correction.

Differential expression was also observed in the caspases ^31^, including the executioner caspase, caspase 3 (CASP3), which was highly expressed in the control suspension cells and was maintained after treatment. In the adherent population, caspase 3 expression only rose after treatment. Suspension cells also displayed increased levels of (uncleaved) pro-caspase 3 protein compared with the adherent population (Fig. 4C & D). Immunofluorescence staining indicated that pro-caspase 3 localises to the cortex in rounded, compact cells (white arrows) (Fig. 4E & F). This pattern was specific to non-cleaved pro-caspase 3, as cleaved (active) caspase 3 was only observed with RAS inhibitors and apoptosis-inducing positive controls (Supplementary Fig. 4C & D).

Collectively, our data suggest that key apoptotic machinery is maintained differently in the compact versus elongated cells, which could result in an altered apoptotic threshold, leaving compact cells more vulnerable to cell death when RAS is inhibited. Untreated compact cells had higher levels of the executioner pro-caspase 3 but also anti-apoptotic factors such as cIAP2 and Bcl-2, which were lost following RAS inhibition. This suggests the hypothesis that loss of anti-apoptotic factors following RAS inhibition allows the highly abundant pro-caspase 3 to be activated, executing apoptosis within this specific population.

### Cell death is no longer morphology-specific when the apoptotic machinery is targeted

If the maintenance of anti-apoptotic machinery post-RAS inhibition permits elongated cell survival, we reasoned that interfering with apoptotic pathways would abolish the difference between elongated and compact cells (Fig. 5A). First, to confirm that cell death occurs via caspase-dependent apoptosis rather than an alternative pathway ^32^, we combined the caspase inhibitor Q-VD-0Ph with daraxonrasib, which abolished cell death entirely (Fig. 5B & C). We then co-treated cells with birinapant, an IAP inhibitor, which triggers degradation of the cIAPs and relieves caspase inhibition ^29^. Combining RAS and IAP inhibition increased the percentage of cells undergoing apoptosis (Fig. 5D & G). Crucially, combining RAS and IAP inhibition resulted in a more equivalent proportion of both compact and elongated cells dying (Fig. 5E & H), with cell death being observed in elongated cells (Fig. 5F).

**Figure 5:**
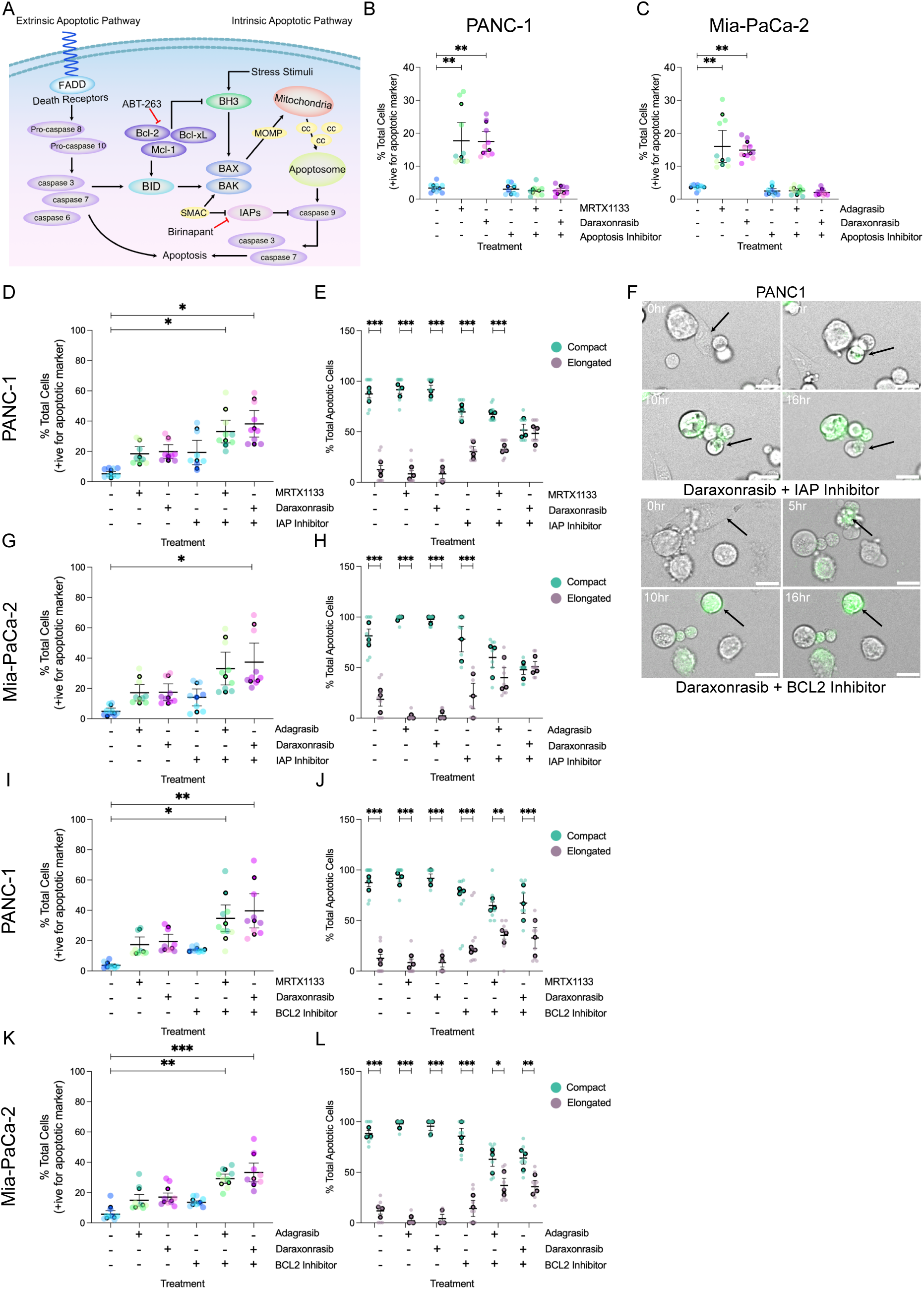
Cell death is no longer morphology-specific when the apoptotic machinery is targeted. **(A)** Schematic detailing the intrinsic and extrinsic apoptotic pathways. The extrinsic pathway is activated by the binding of death ligands to receptors on the cell surface. In the intrinsic pathway, Bcl-2 family proteins mediate mitochondrial membrane permeabilisation and cytochrome c (cc) release (adapted from Mustafa et al. 2024 ^33^). Inhibitors targeting the apoptosis pathway are highlighted with a red bar indicating their target. **(B)** Percentage of PANC-1 cells undergoing apoptosis as visualised by time-lapse microscopy with Apotracker™ Green over 16 hours of treatment with 200nM MRTX1133 or 1μM daraxonrasib, with and without 500nM Q-VD-OPh (apoptosis inhibitor) co-treatment. **(C)** Percentage of Mia-PaCa-2 cells undergoing apoptosis as visualised by time-lapse microscopy with Apotracker™ Green over 16 hours of treatment with 100nM adagrasib or 1μM daraxonrasib, with and without 500nM Q-VD-OPh (apoptosis inhibitor) co-treatment. **(D)** Percentage of PANC-1 cells undergoing apoptosis as visualised by time-lapse microscopy with Apotracker™ Green over 16 hours of treatment with 200nM MRTX1133 or 1μM daraxonrasib, with and without 10μM birinapant (IAP inhibitor). **(E)** The % of apoptotic cells (shown in D) that have a compact or elongated phenotype. **(F)** Representative montage of PANC1 cells over the 16 hours of treatment with 1μM daraxonrasib with and without 10μM birinapant (IAP inhibitor) or 1μM daraxonrasib with and without 5μM ABT-263 (BCL-2 inhibitor). Black arrows highlight the elongated cells dying only in the presence of the IAP inhibitor (scale bar 20μm). **(G)** Percentage of Mia-PaCa-2 cells undergoing apoptosis as visualised by time-lapse microscopy with Apotracker™ Green over 16 hours of treatment with 100nM adagrasib or 1μM daraxonrasib, with and without 10μM birinapant (IAP inhibitor). **(H)** The % of apoptotic cells (shown in G) that have a compact or elongated phenotype. **(I)** Percentage of PANC-1 cells undergoing apoptosis as visualised by time-lapse microscopy with Apotracker™ Green over 16 hours of treatment with 200nM MRTX1133 or 1μM daraxonrasib, with and without 5μM ABT-263 (BCL-2 inhibitor). **(J)** The % of apoptotic cells (shown in I) that have a compact or elongated phenotype. **(K)** The percentage of Mia-PaCa-2 cells at the beginning of the time-lapse experiment undergoing apoptosis over 16 hours of treatment with 100nM adagrasib or 1μM daraxonrasib, with and without 5μM ABT-263 (BCL-2 inhibitor). **(L)** The % of the total apoptotic cells (shown in L) that represent either the compact or elongated cells. For all experiments, three independent replicates are shown with the mean ± SEM. *p<0.05, **p<0.01, ****p<0.0001, (B, C, D, E, I, L) one-way ANOVA, Dunn’s multiple comparisons test, (E, H, J, M) two-way ANOVA, Šídák multiple comparisons test.

This was also true when the RAS inhibitors were combined with the Bcl-2 family-targeting inhibitor ABT-263, which binds Bcl-2, Bcl-xL, and Bcl-w, freeing pro-apoptotic factors (Fig. 5I-L). However, in both cases, treatment with IAP and BCL inhibitors alone resulted in more apoptosis in compact cells, suggesting these cells are intrinsically more sensitive to apoptosis. Notably, when treating with the TRAIL agonist, conatumab, we did not see the same pattern of selective cell death in the compact cells, with or without co-inhibition of RAS. Therefore, the selective sensitivity to apoptosis in the compact cells appeared to be only in relation to the intrinsic apoptotic pathway (Supplementary Fig. 5E & F) ^33^.

Together, our data show that targeting the intrinsic apoptotic pathway overcomes the survival mechanisms in the elongated cells, and RAS inhibition-induced cell death is no longer specific to the compact cell morphology.

### Manipulating cell shape increases the efficiency of RAS inhibition

Considering that highly contractile, rounded cells exhibit higher rates of apoptosis, we explored this relationship further by manipulating cell morphology. We have shown that decreasing contractility and increasing spreading by inhibiting ROCK or Myosin II, reduces apoptosis following RAS inhibition (Fig. 3C-F). Conversely, forcing cells to become rounder could increase apoptosis and therefore sensitivity of PDAC cells to RAS inhibition. To test this, we cultured cells atop hydrogels of varying stiffnesses, where cells adopt a rounder morphology on the soft gels compared to stiff (Fig. 6A & B). Cells on the softer gels showed a greater response to RAS inhibition, with a more pronounced drop in cell number after 72 hours of treatment (Fig. 6C & D). As one of the defining features of PDAC tumours is their high stiffness and complex microenvironments ^34^, and cells of different morphologies are seen in different parts of the PDAC tumours ^35^, this highlights how heterogeneity in cell morphology, produced by interaction with substrate-specific mechanical properties, can influence response to RAS-targeting agents ^36^.

**Figure 6:**
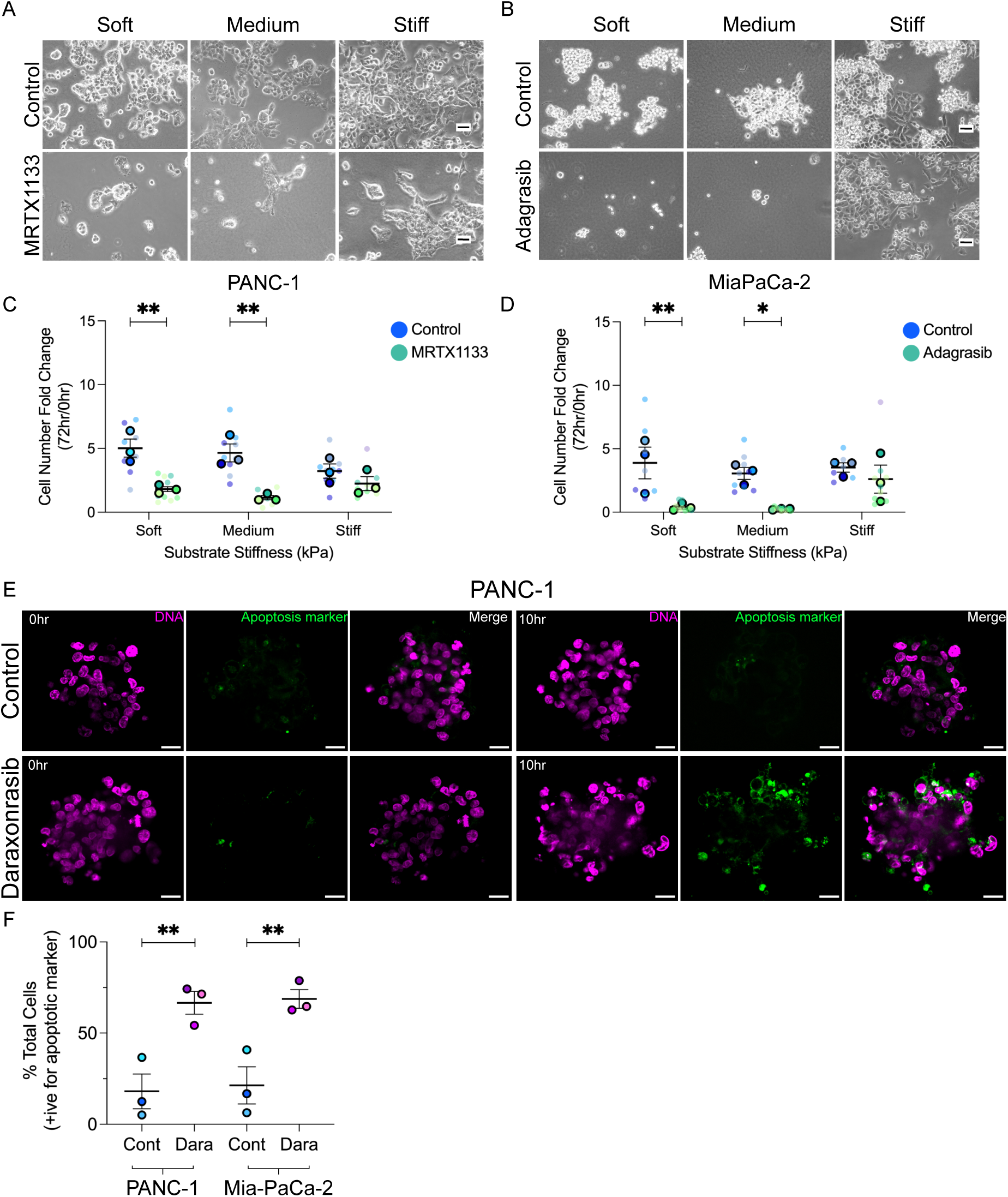
Manipulating cell shape can increase apoptosis in response to RAS inhibition. **(A)** Representative images of PANC-1 cells grown on soft (0.7kPa), medium (2kPa) and stiff (9kPa) collagen-coated hydrogels after 72 hours of 200nM MRTX1133 treatment (scale bar 40μm). **(B)** Representative images of Mia-PaCa-2 cells grown on soft (0.7kPa), medium (2kPa) and stiff (9kPa) collagen-coated hydrogels after 72 hours of 200nM MRTX1133 treatment (scale bar 40μm). **(C)** Change in the number of PANC-1 cells after 72 hours of 200nM MRTX1133 treatment. **(D)** Change in the number of Mia-PaCa-2 cells after 72 hours of 100nM adagrasib treatment. **(E)** Representative images of PANC-1 cells grown in 3D, under 1μM daraxonrasib treatment, over 16 hours (scale bar 25μm), with the apoptosis marker, Apotracker^TM^. **(F)** Percentage of PANC-1 and Mia-PaCa-2 cells undergoing apoptosis over 16 hours of treatment with 1μM daraxonrasib. For all experiments, three independent replicates are shown with the mean ± SEM. *p<0.05, **p<0.01, ****p<0.0001, (C & D) two-way ANOVA, Šídák multiple comparisons test, (F) one-way ANOVA, Šídák multiple comparisons test.

We then cultured cells in 3D in Matrigel®, where all cells adopted a rounded morphology due to lack of adhesion to a flat substrate. Time-lapse imaging of both PANC-1 and Mia-PaCa-2 cells with an apoptosis tracker (Fig. 6E) revealed that 60-80% of cells underwent apoptosis in the initial 16 hours after treatment with daraxonrasib (Fig. 6F), higher than the 10-20% observed in 2D culture (Fig. 1H & I). Thus, forcing cells to adopt a spherical morphology makes them intrinsically more sensitive to RAS inhibition-induced apoptosis.

Taken together, our data suggest that cells with different morphologies maintain their apoptotic machinery differently, leading to disparities in their apoptotic threshold, with rounded and contractile cell morphology rendering cells more vulnerable to apoptosis following RAS inhibition. Crucially, we can alter the response of PDAC cells to RAS inhibition by manipulating either the apoptotic machinery or cell morphology and contractility.

## Discussion

RAS inhibitors promise to revolutionise PDAC patient care, offering the first hope of targeted treatment that hits a key disease driver, KRAS ^1^. However, intrinsic and acquired resistance to these compounds is a clinical challenge ^6^. Here we showed that PDAC cell lines display inherent heterogeneity in response to RAS inhibition, regardless of whether the inhibitor was mutant-specific (MRTXX1133 or adagrasib) or the pan-RAS(ON) targeting agent daraxonrasib and that differences in cell morphology predict sensitivity to apoptosis.

PDAC tumours consist of cells of varying morphology ^35^, with subtypes defined by their transcriptional profile, often as basal-like, classical-like and quasi-mesenchymal ^37, 38^. Considering that distinct cell morphology has been correlated with differences in functional traits such as signalling pathway dependency and gene expression, as well as invasive and metastatic potential ^39^, we used automated morphological phenotyping to demonstrate a link between cell-fate decision-making and morphology. We identified a subpopulation of rounded, low-adhesive, and highly contractile cells that have increased sensitivity to apoptosis following RAS inhibition.

The high levels of p-ERM and p-MCL2, low adherence and membrane blebbing in apoptosis-sensitive cells are reminiscent of amoeboid cells ^25, 27, 40^, which have been observed in PDAC tumours and are associated with increased invasion and metastasis ^26^. Our findings raise the possibility that PDAC amoeboid cells could be more dependent on KRAS signalling for survival and therefore selectively eliminated following treatment with RAS inhibitors. RAS inhibition has been shown to induce changes to morphological characteristics such as increasing cell area and focal adhesions in PDAC cell lines ^39^, as well as changes in the populations of mesenchymal and classical cell states ^36^. Our data suggest that these changes could be the result of rounded cells dying, indicating that amoeboid and contractility markers could predict sensitivity to RAS inhibition in PDAC tumours.

We found that rounded cells are more susceptible to apoptosis following RAS inhibition due to differential regulation of the apoptotic machinery. A post-treatment drop in cIAP1, BCL2, BCL2A1 and BCL2L2 indicated that the anti-apoptotic machinery, which is upregulated by oncogenic RAS ^41^, is diminished only in this population ^29, 30^. The continued maintenance of anti-apoptotic machinery may explain how the elongated, adherent cells remain viable. In comparison to elongated cells, compact cells have elevated pro-caspase 3; however, we hypothesise that this is not sufficient to trigger apoptosis when RAS signalling maintains the expression of anti-apoptotic factors, such as cIAP1 and BCL-2 family members. Conversely, following RAS inhibition, the suppression of apoptosis by these factors is alleviated, permitting cleavage of caspase and rapid induction of apoptosis, producing the surge of early apoptotic events observed in our live-cell imaging experiments. As such, we were able to increase cell death in apoptosis-resistant elongated cells by targeting the apoptotic machinery, providing evidence that co-targeting the apoptotic pathway is a viable treatment to enhance the efficacy of RAS inhibitors ^18, 41^.

Demonstrating that intrinsic RAS resistance is a product of cell shape, we find that we can shift the balance between apoptosis and survival following RAS inhibition by manipulating cell shape, adhesion and contractility. Decreasing contractility using ROCK or myosin inhibitors decreases apoptosis, while culturing cells in conditions where they are rounder, on soft hydrogels or in 3D increases sensitivity to RAS inhibitors. This is supported by previous findings that RAS inhibitors exhibit greater potency on cells in 3D culture systems ^42, 43^. Thus, interactions between the mechanical properties of the cell, the microenvironment, and KRAS signalling may be mediating the response to RAS inhibition.

It remains unclear whether adhesion, contractility or membrane blebbing is the key factor that determines sensitivity to apoptosis, due to their interlinked nature. Plasma membrane composition and curvature can influence RAS signalling by stimulating nanoclusters of active RAS ^44^. Blebs have also been reported to function as hubs of survival signalling ^45^, which may be lost here after RAS inhibition. Integrin-mediated adhesion and mechano-sensing pathways have also been implicated in acquired resistance to RAS inhibition ^46^. However, we find that cells are sensitive to apoptosis in 3D culture in Matrigel®, where cells are surrounded by ECM, suggesting that spreading on a 2D substrate and mechanosensing pathways may promote survival of elongated adherent cells rather than purely ECM-adhesion. This has implications for the efficacy of these compounds *in vivo*: PDAC tumours are notoriously stiff ^34^; the structure and complexity of the microenvironment differ between different areas of the tumour, which is likely to influence PDAC cell morphology and adhesion ^35, 47^. Consequently, tumour heterogeneity may promote the survival of pockets of cells contributing to the establishment of a long-term resistant population ^36^.

Overall, our findings reveal cell morphology to be a new predictor of sensitivity to apoptosis following RAS inhibition in pancreatic cancer cells, which could underlie the heterogeneity ^15^ of response between different cells and contribute to the acquisition of resistance. Understanding and predicting mechanisms of resistance to RAS inhibitors is crucial for realising their benefit for patients with PDAC.

## Materials and Methods

### Cell Culture

PANC-1 (heterogeneous KRAS alleles: G12D and WT and homozygous missense TP53 mutations) and Mia-PaCa-2 (homozygous KRAS allele: G12C and homozygous missense TP53 mutations) ^19^ cells were cultured in DMEM high glucose, pyruvate (Fisher, 13345364), with 5% penicillin-streptomycin (Fisher Scientific, 15140-122) and 10% foetal bovine serum (FBS) (SLS, F7524-500ML) at 37°C and 5% CO2. The cell lines used in this study were authenticated using STR profiling (ATCC).

### Cell Culture on Hydrogels of Different Stiffnesses

Polyacrylamide (PAA) hydrogels of varying stiffnesses were prepared as previously described ^48^. Briefly, 1M NaOH was used to treat glass-bottomed dishes (IBIDI, 81158) for one hour at room temperature. Cleaning was then completed with ethanol, and the dishes were incubated for 1 hour at room temperature with Bind-Saline (Abbexa, 082155), before ethanol cleaning. PAA gel mixes were prepared by mixing 40% acrylamide (BioRad,1610140), 2% bis-acrylamide (BioRad,16101402), with 0.5% of 10% ammonium persulfate and 0.05% of N,N,N, N′-tetramethylethylenediamine (Sigma, T-9281), in PBS. The following acrylamide/bis-acrylamide ratios were used for different stiffness gels: stiff ∼9 kPa: 18.8% acrylamide/5 % bis, medium ∼2 kPa: 13.7% acrylamide/3.5 % bis and soft ∼0.7 kPa: 10% acrylamide/1.5 % bis.

PAA solution (22 µl) was pipetted onto the dish, and an 18mm coverslip (VWR, 631-0669), was placed on top. The solution was left to polymerise for one hour. PBS was then applied, and the coverslip was removed. Functionalisation was completed with Sulpho-SANPHA (1 mg/ml; sulfosuccinimidyl 6-(4′-azido-2′-nitrophenylamino) hexanoate) (MERCK, 803332), treated for 5 minutes under an ultraviolet lamp at 365nm. Gels were then washed and coated with 0.5mg/ml collagen (Corning® Collagen I from rat tail, 354249), overnight at 4°C. Gels were then pre-incubated with media for 30 minutes before the addition of cells.

Brightfield images were taken using an Olympus CKX53 with a 20x objective, with three fields of view taken per well. Cell number was counted using Fiji ^49^.

### 3D Cell Culture

A thin layer of Matrigel® (Corning, 354230) was coated onto a glass-bottom 8-well chamber (IBIDI, 80807) and polymerised for 30 minutes at 37°C. Cells were then seeded in a mixture of complete cell media with 2% Matrigel®. After overnight incubation at 37°C and 5% CO_2_, complete media was applied. After a further 48 hours of incubation, cells were subsequently incubated with 1:1000 SPYDNA-650 (Tebu-Bio, CY-SC501) for one hour. After washing with PBS twice and re-applying media, drug treatments and 500nM Apotracker™ Green (BioLegend 427403) were applied.

Widefield, brightfield and fluorescence time-lapse imaging was carried out on the Nikon Ti EXP with the 40x objective at 5-minute intervals for 16 hours at 37°C and 5% CO_2_.

### Drug Treatments

The small-molecule inhibitors used in this study are detailed in Table 1.

**Table 1:** Small molecule inhibitors.

| Drug name | Target | Concentrations | Company | Cat number |
|---|---|---|---|---|
| Adagrasib | KRAS G12C | 10nM-1μM | MedChemExpress | HY-130149 |
| MRTX1133 | KRAS G12D | 100nM-1μM | MedChemExpress | HY-114277 |
| Daraxonrasib | Pan-RAS | 0.5-5μM | MedChemExpress | HY-148439 |
| H-1152 | ROCK | 5μM | Cambridge Biosciences | HY-15720A |
| Blebbistatin | Myosin II | 10μM | Sigma | B0560 |
| Birinapant | IAP agonist | 10μM | Cambridge Biosciences | HY-16591 |
| Conatumumab | TRAIL agonist | 5μg/ml | Cambridge Biosciences | HY-P99260 |
| Staurosporine | Apoptosis inducer | 10μM | Cambridge Biosciences | HY-15141 |

### Immunofluorescence

For immunofluorescent staining, cells were seeded onto 0.5mg/ml collagen-coated (Corning® Collagen I from rat tail, 354249) 8-well chambers (IBIDI, 80807). Cells were plated and left to adhere overnight. Cells were fixed using 4% paraformaldehyde (PFA) and incubated at room temperature for 20 minutes. Cells were subsequently permeabilised for 5 minutes at room temperature with 0.2% Triton-X 100 in PBS.

5% bovine serum albumin (BSA) in PBS was applied for 30 minutes at room temperature. Cells were then incubated with the primary antibody in 1% BSA in PBS. Primary antibodies included phospho-myosin light chain II (Ser19) rabbit polyclonal antibody (Cell Signaling Technology, 3671), phospho-Ezrin (Thr567)/radixin (Thr564)/moesin (Thr558) (48G2) rabbit monoclonal Antibody (Cell Signaling Technology, 3726), pro-caspase 3 (31A893) mouse monoclonal antibody (Fisher, MA1-41163), and cleaved-caspase 3 (Asp175) rabbit polyclonal antibody (Cell Signaling Technology, 9661). After primary antibody incubation was complete, a secondary antibody was applied in 1% BSA in PBS with 1:1000 DAPI (Invitrogen, D3571), 1:1000 phalloidin-tritc (Sigma, R415) and 1:1000 Alexa Flour™ 488 goat anti-rabbit IgG (H+L) (Fisher, A11064), 1:1000 Alexa Flour™ 488 donkey anti-mouse IgG (H+L) (Fisher, A21202) or 1:1000 Alexa Fluor™ 594 donkey anti-rabbit IgG (H+L) (Fisher, A21207).

For the pro-caspase 3 antibody (Fisher, MA1-41163), the membrane stain, CellMask™ plasma membrane stain (Thermofisher, C37608), was applied to the cells at 1:1000, for 10 minutes at 37°C and 5% CO_2_ immediately before fixation. Fixation was completed with 4% PFA for 10 minutes and permeabilised with 0.1% Triton-X 100 in PBS for 5 minutes. The secondary antibody comprised 1% BSA in PBS with 1:1000 DAPI (Invitrogen, D3571), and Alexa Fluor 594 goat anti-mouse IgG (H+L) (Fisher, A11005).

AiryScan confocal imaging was carried out using a Zeiss LSM980 Airyscan 2 Confocal, 63x objective.

### Proliferation Assays

Cells were seeded in 96-well glass-bottomed plates (Greiner Bio-One, 655098) and incubated at 37°C and 5% CO_2_ overnight. Drug treatments were applied and cells incubated for the time detailed in the figure legends. Fixation, permeabilisation, and staining were completed as detailed above, with 1:1000 DAPI (Invitrogen cat no. D3571) applied as the only stain and cells left in PBS for imaging. Plates were imaged with either an ImageXpress micro with a 2x objective and analysed with MetaXpress and Custom Module Editor software in the Sheffield RNAi Screening Facility, or an InCell Analyser 2200, and cells were counted with CellProfiler ^50^. In both cases, the entire well was imaged.

### Beta-Gal Assays

Cells were seeded in a 6-well plate (VWR, 734-2323) and left to adhere overnight. Treatment was added, and the cells were incubated for 120 hours. At this time, the Senescence β-Galactosidase Staining Kit (Cell Signaling Technology, 9860) was utilised, and the plate was processed according to the manufacturer’s instructions. Brightfield images were taken on the Olympus CKX53, with a 20x objective. Three fields of view were taken per well. The number of cells and the number of cells positive for β-Galactosidase were counted on Fiji.

### Live Cell Imaging and Apoptosis Assay

For live-cell microscopy, cells were seeded onto 0.5mg/ml collagen-coated (Corning® Collagen I from rat tail, 354249) glass-bottom plates or 8-well chambers (IBIDI, 82427 or 80807). Cells were plated and left to adhere overnight. Widefield, brightfield and fluorescence time-lapse imaging was carried out on the Nikon Ti EXP at 37°C and 5% CO_2_. Magnification and experiment length are detailed in the figure legends.

For the apoptosis assay, 500nM Apotracker™ Green (Biolegend, 427403) was spiked in with the drug treatment, as detailed in the figure legends.

### Western Blot

To collect lysate, cells were washed with ice-cold PBS and disrupted with lysis buffer (50nM Tris (pH7) and 1% SDS in PBS). Lysate was transferred into a QiaShredder (Qiagen, 79654) and centrifuged for 5 minutes at 6000rpm. The extracted protein was loaded onto a 4-15% mini protein TGX stain-free gel (BioRad, 4568081 or 4568085) and ran for 75 minutes at 100V. The protein was transferred to an FL-PVDF membrane (Merck, IPFL00010) in transfer buffer for 75 minutes at 100V. The membrane was washed thrice with TBST (Tris-buffered saline, 0.1% Tween), then blocked with 5% BSA in TBST for one hour at room temperature.

The membrane was then incubated with the primary antibody, with agitation, overnight at 4°C. Antibodies used include phospho-p44/42 MAPK (Erk1/2) (Thr202/Tyr204) (D13.14.4E) rabbit monoclonal antibody (Cell Signaling Technology, 4370), p44/42 MAPK (Erk1/2) rabbit monoclonal antibody (Cell Signaling Technology, 9102), phospho-ezrin (Thr567)/radixin (Thr564)/moesin (Thr558) (48G2) rabbit monoclonal antibody (Cell Signalling Technology, 3726), caspase 3 full length and large fragment rabbit polyclonal antibody (Cell Signaling Technology, 9662), and α-tubulin (DM1A) mouse monoclonal antibody (Cell Signaling Technology, 3873).

After primary antibody incubation, the membrane was washed with TBST three times and incubated with the secondary antibody for one hour at room temperature, with agitation. Secondary antibodies applied were IRDye 800CW anti-mouse IgG (Licor, 925-32210) for α-tubulin and IRDye 680CW anti-rabbit IgG (Licor, 926-68071) for all other primary antibodies and the membrane was incubated for one hour at room temperature. The membrane was washed with TBST three times, then rinsed with water. Images were taken on the Licor Odyssey Sa system, and band intensities were quantified with Image Studio Lite software and normalised to the expression of a housekeeping protein.

### Flow Cytometry

Cells were seeded and left to adhere for 24 hours. Drug treatments were applied as detailed in the figure legends. Cells were then subjected to a 1-hour EdU pulse, after which cells were fixed and prepared for flow cytometry according to the Click-iT™ Plus EdU Alexa Fluor™ 488 Flow Cytometry Assay Kit (ThermoFisher C10632). In brief, cells were detached using 0.25% Trypsin-EDTA and centrifuged to form a pellet. Unless stated otherwise, the supernatant was always discarded following centrifugation, and all centrifugation after this point was conducted at 4°C, 2000 x g for 3 min.

The cell pellet was resuspended in 1% BSA in PBS to wash the cells and then centrifuged. Following this, the pellet was resuspended in fixative and incubated at room temperature for 15 min. After fixation, cells were washed with 1% BSA/PBS, centrifuged, and then resuspended in a saponin-based permeabilisation and wash reagent and incubated for 15 minutes at room temperature. The cells were then incubated with a reaction cocktail containing fluorescent dye picolyl azide (Alexa Fluor 488), copper protectant, reaction buffer additive, and PBS for 30 minutes at room temperature. Following this, cells were washed with a saponin-based permeabilisation and wash reagent, centrifuged, and the samples were resuspended in 1% BSA in PBS. Samples that were to be stained with propidium iodide (PI) were centrifuged at 4°C, and the resulting supernatant was discarded. The pellet was then resuspended in 50 µg/ml RNase (ThermoFisher, cat. EN0531) and incubated at 4°C for 5 minutes while protected from light and then stained with 0.5 mg/mL PI (BioLegend UK 421301) diluted 1:100 in cell staining buffer (BioLegend UK 420201). Samples were kept at 4°C overnight before flow cytometry.

Flow cytometry was performed using the five-laser Cytek Aurora™ in conventional flow cytometry mode, and individual detector voltages were manually determined for each channel using unstained controls and optimised to ensure all cells remained on scale. Cells were gated according to the live cell population, followed by doublet discrimination to isolate single cells using SpectroFlo® software (v3.3.0, Cytek Biosciences, Fremont, CA). Gating for G0/1, S, and G2/M phases was established on the single-cell population. The cell cycle phase distributions were then determined by first establishing the sum of all single cells across all phases (*N*_Total_ = *N*_G1/0_ + *N*_S_ + *N*_G2/M_), and then dividing the cell count of each phase by the sum total ((*N*_Phase_/*N*_Total_) x 100).

### RNA sequencing and Analysis

Segregation of the compact cells was performed using a physical shake-off method, which takes advantage of their low adherence to encourage them into suspension, as previously described ^28^. Adherent cells were disrupted by incubating with trypsin-EDTA solution 0.25% (Thermofisher cat no. 11570626). RNA was extracted according to the manufacturer’s instructions (Qiagen cat no. 74104). Sample purity was confirmed with a NanoDrop ND 1000 Spectrophotometer (260/280 ratios between 1.8-2), and concentration was above 20ng/µl.

Sample integrity and quality control, library construction, sequencing and alignment to a reference genome were carried out by Novogene (Cambridge, UK). The Bioconductor DESeq2 R package (1.46.0) was used to conduct differential analysis within RStudio for the estimation and visualisation of dispersion, log2FoldChanges, and adjusted p-values ^51, 52^.

### CellPhePy

The CellPhyPy pipeline ^22, 23^ was utilised to characterise and classify cellular phenotypes from time-lapse videos. Cells were segmented using CellPoseSAM ^53^. Segmented cells were then tracked over time using Trackmate to produce a set of phenotypic feature time series for each cell ^54^. Specific settings were optimised for each cell line.

A range of cellular features were calculated across the full time-lapse video (16 hours), spanning categories of shape, size, texture, and movement, using CellPhePy, for cells tracked for at least 50 frames. Cells were clustered based on hierarchical clustering, and a separation score was calculated for each feature to identify discriminatory variables by minimising within-group variance and maximising between-group variance. Only features with a separation score higher than the optimal separation score, calculated with the elbow method, were included as filtered features and used to classify unseen cells.

Principal component analysis was used with the filtered features to assess how separate the clusters’ morphology and behaviour are, and to identify what features, or PC values, lead to these differences. K-means is then used to cluster cells based on the optimised list of filtered features.

For PANC-1, 586 cells were used as the training untreated set. For MIA-PaCa-2, 1332 cells made up the training, untreated data set, due to greater proliferation rates. To cluster cells treated with RAS inhibitors, cells were segmented and tracked as above. Then, an XGBoost classifier was trained to predict the clusters of these ‘unseen’ cells with the filtered features to segregate and provide unbiased clustering. Clustering was checked by eye.

### Cell classification from a single time frame

For in-depth analysis of cell shape in the dying cells, the definition of cell morphology was completed on the first frame of the time-lapse image, to ensure rounding during cell death did not interfere with the classification. Cells were defined as either ‘compact’ or ‘elongated’ based on differentiation by select features detailed below. Features were selected for use in this analysis based on the separation scores and the suitability of the measurements to be related to single images, from time-series calculations. The classification threshold for each of the selected features was calculated based on the distribution in the CellPhePy dataset. Cells with an indeterminate cell phenotype, such as those appearing from outside of the field of view or remaining in contact with the edge of the field of view, were removed from the analysis.

For PANC-1 cells, ‘compact’ cells were defined by rectangularity (rect), defined as the elongation of the cell (measured as round in ImageJ) and the radius (rad), defined as the average distance of the boundary pixels from the centroid. Cluster 1 cells were rounder and so had a higher rect_mean. A threshold of 0.60 was used. Cluster 3 cells had a higher rad_mean and were defined as ‘elongated’ if this exceeded 20. Intermediate cells were considered unclassified and excluded from the analysis (Supplementary Fig. 4A & C).

For Mia-PaCa-2 cells, ‘compact’ cells were defined by length and area. Length is the maximum vertical or horizontal distance across the cell, and area is the number of pixels within the cell. To be defined as a ‘compact cell’, a cell had to be < 30.16µm in length and have an area < 449µm. Cluster 2 and 3 cells are not distinguishable using only these metrics and have been consolidated into the ‘elongated cell’ category. These include all cells with a length of ≥ 30.16µm and an area > 449µm. Cells outside of these ranges were considered unclassified and removed from the dataset (Supplementary Fig. 4B & D).

For single-cell seeding, one cell was seeded onto 0.5mg/ml collagen-coated (Corning® Collagen I from rat tail, 354249). Cells were left to adhere for six hours, at which point phenotypes were classified. Classification was repeated at 24, 48 and 72 hours (Supplementary Fig. 4H-K).

### Statistics

Fiji was used for image analysis and cell shape measurements ^49^. Graphs were produced and statistical tests carried out using GraphPad Prism (version 11.0.0 for Windows/Mac, GraphPad Software, San Diego, California, USA, www.graphpad.com), unless otherwise stated. SuperPlots are presented to display reproducibility and variability. Biological replicates are displayed with different colours, with technical replicates matching but displayed at 50% opacity ^55^. Details of the statistical test used can be found in the figure legends. R and RStudio were used to analyse RNA sequencing data (version 4.4.2) R Core ^56^. Python was used for CellPhePy (version 3.12.10).

## Acknowledgements

V.H.H and H.K.M were supported by a Sir Henry Dale Fellowship jointly funded by the Wellcome Trust and the Royal Society (222575/Z/21/Z). This work was also funded by Yorkshire Cancer Research (Award reference number YCRSPF\NC\2025\126). I.J.D was supported by the Medical Research Council through the Discovery Medicine North (DiMeN) Doctoral Training Partnership. LW and SL were supported in the development of CellPhePy, which enabled the analyses presented in this study, through funding from the BBSRC (BB/S507416/1 and BB/Y513970/1) and the Wellcome Trust (310891/Z/24/Z). Imaging work was performed at the Wolfson Light Microscopy Facility, using the Zeiss LSM980 Airyscan 2 Confocal (MRC grant MR/X012077/1) microscope. Flow cytometry was performed at the University of Sheffield Flow Cytometry Core Service. High-throughput imaging was performed in the Sheffield RNAi Screening Facility. We thank Natasha Aley for providing PDAC cell lines, Rachel Elsey for assistance with 3D culture, Darren Robinson and Nick Van Hateren for microscopy support and Susan Clark and Kay Hopkinson for flow cytometry support.

---

**Supplementary Figure 1:**
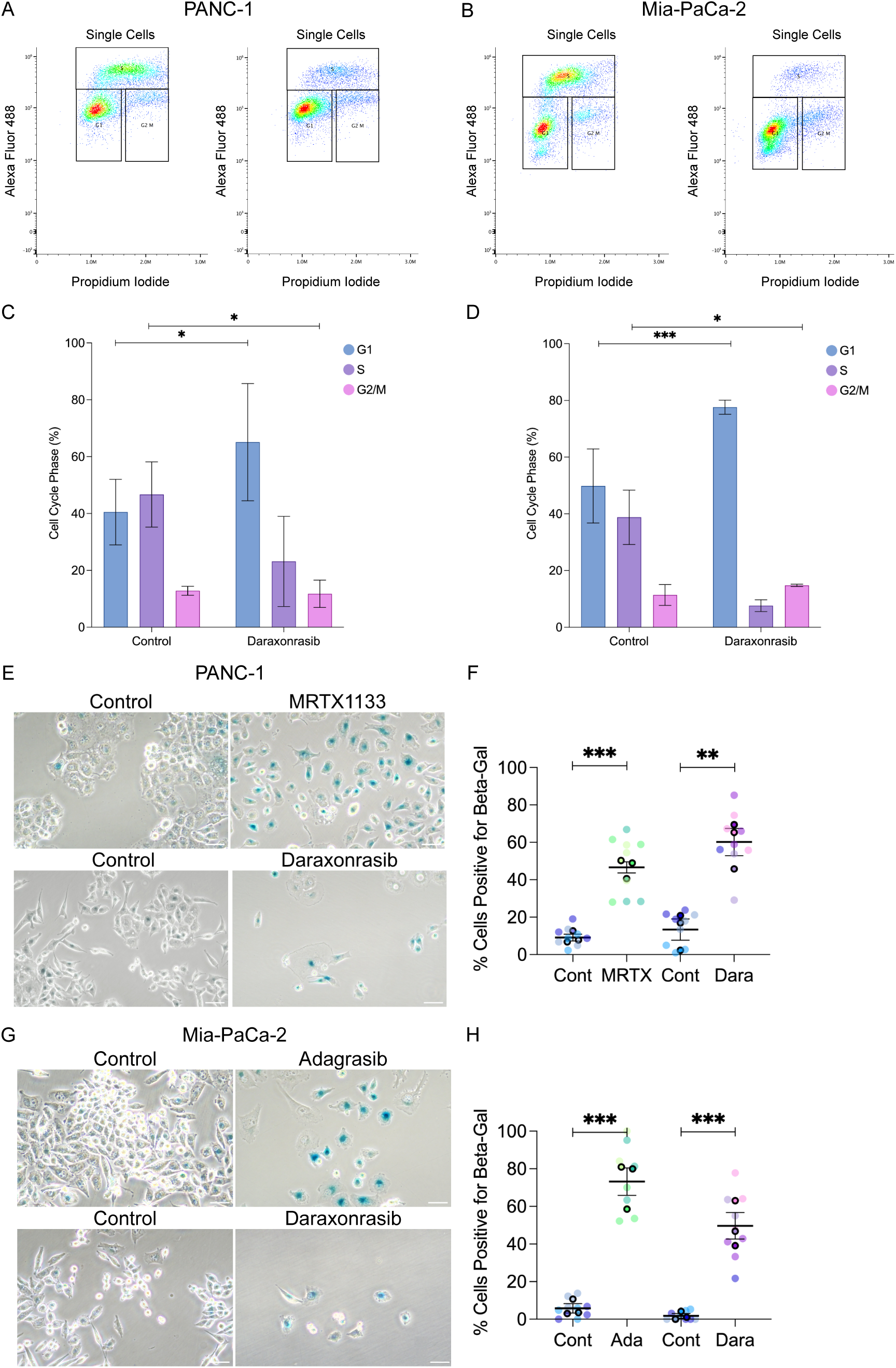
Effects of RAS inhibition on the cell cycle. **(A)** Representative two-parameter flow cytometry dot plots of PANC-1 cells pulse-labelled with EdU, whereby active DNA synthesis (EdU-AlexaFluor488) was plotted against total DNA content (propidium iodide). Gating of single cells was used to identify distinct populations of cells in G0/1, S, and G2/M phases. **(B)** Representative gating of single cells to identify the proportion of cells in different stages of the cell cycle via propidium iodide and EdU (Alexa Fluor 488) staining. **(C)** Statistical quantification of the proportion of PANC-1 cells determined to be in G0/1, S, or G2/M phase following either a vehicle control (DMSO + water) or 16 hours 1µM daraxonrasib treatment, as derived from the gating strategy shown in (A). **(D)** The percentage of Mia-PaCa-2 cells in the G1, S or G2/M cell cycle phase after 16 hours of 1µM daraxonrasib treatment, using flow cytometry with propidium iodide and EdU staining. **(E)** Representative images of β-galactosidase staining of PANC-1 cells after 72 hours of treatment with 200nM MRTX1133 or 1μM daraxonrasib (scale bar 50μm). **(F)** Quantification of the number of cells positive for β-galactosidase, normalised to the total number of cells at 72 hours. Cells were treated with either 200nM MRTX1133 or 1μM daraxonrasib. **(G)** Representative images of β-galactosidase staining of Mia-PaCa-2 cells after 72 hours of treatment with 100nM adagrasib or 1μM daraxonrasib (scale bar 50μm). **(H)** Quantification of the number of cells positive for β-galactosidase, normalised to the total number of cells at 72 hours. Cells were treated with either 100nM adagrasib or 1μM daraxonrasib. For all experiments, three independent replicates are shown with the mean ± SEM. *p<0.05, **p<0.01, ****p<0.0001, (A & B), mean ± SD, two-way ANOVA, Tukey’s multiple comparisons test, (D & F), mean ± SEM, unpaired t-test.

**Supplementary Figure 2:**
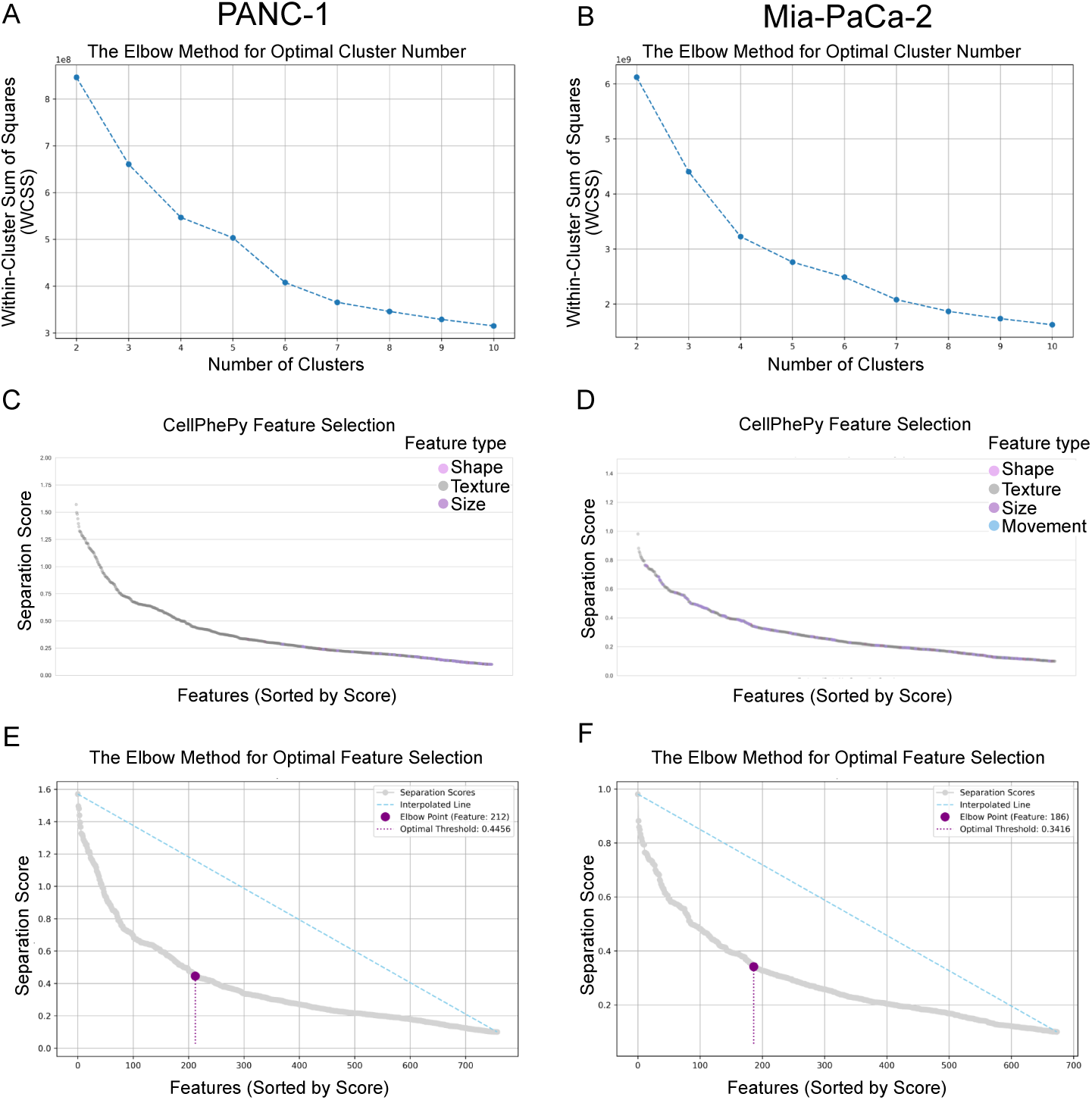
CellPhePy pipeline optimisation. **(A)** The elbow method for determining the optimal number of clusters of PANC-1 cells. This was combined with visual confirmation of cell behaviour. **(B)** The elbow method for determining the optimal number of clusters of Mia-PaCa-2 cells. This was combined with visual confirmation of cell behaviour. **(C)** Separation scores calculated by the CellPhePy pipeline to identify discriminatory groups by minimising within-group variance and maximising between-group variance, for PANC-1 cells. Colour highlights the feature type. Control PANC-1 cells exhibited heterogeneity in shape, texture and size, with features in the texture category showing the greatest differences. These texture features characterise the cell’s internal structure. **(D)** Separation scores calculated by the CellPhePy pipeline to identify discriminatory groups by minimising within-group variance and maximising between-group variance, for Mia-PaCa-2 cells. Colour highlights the feature type. **(E)** The elbow method for optimal feature selection; only features with a separation score higher than the optimal threshold were included in the principal component analysis and used to define clusters. 215 features surpassed the optimised separation score of 0.4456. **(F)** The elbow method for optimal feature selection; only features with a separation score higher than the optimal threshold were included in the principal component analysis and used to define clusters. 188 features surpassed the optimised separation score threshold of 0.3146.

**Supplementary Figure 3:**
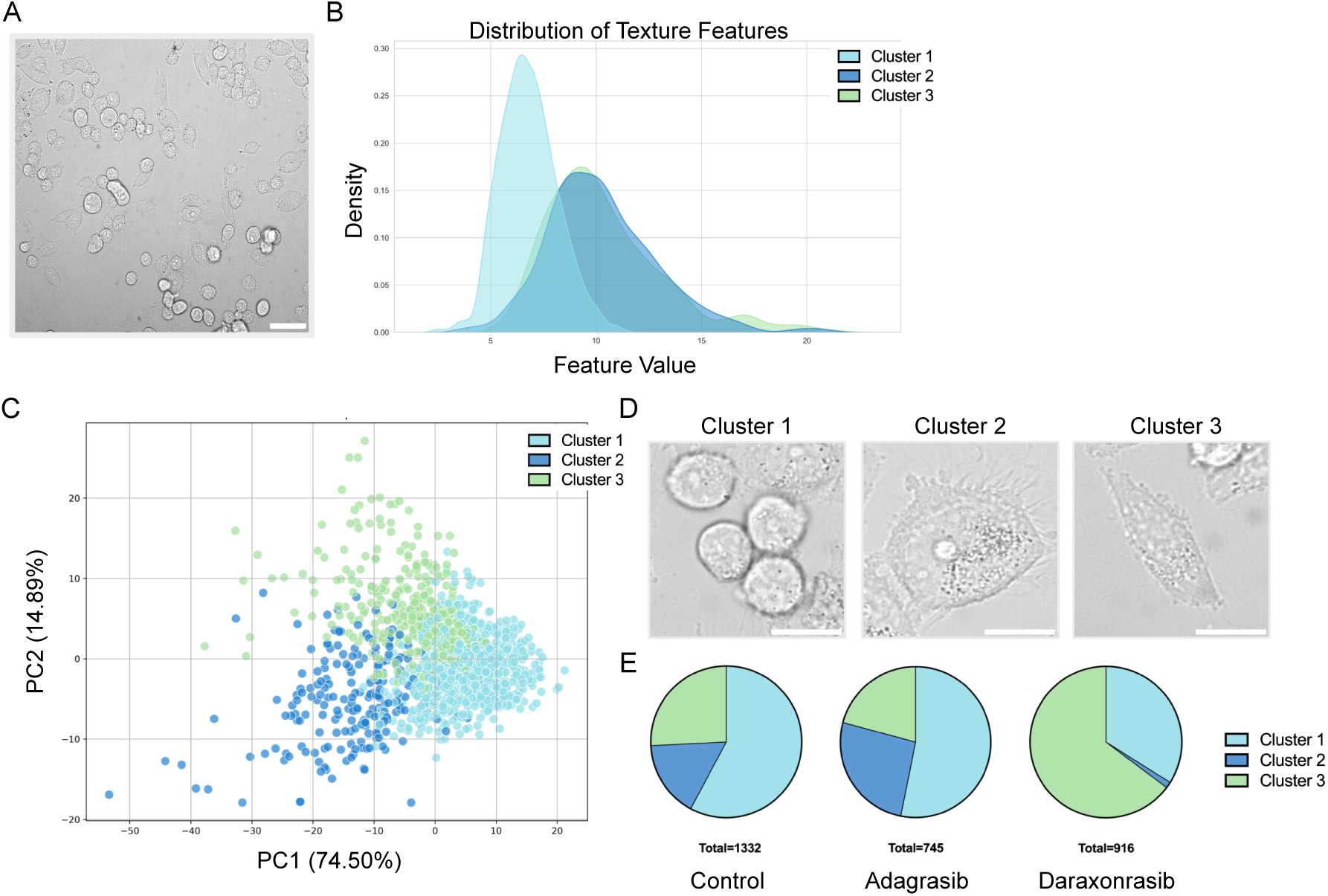
Mia-PaCa-2 PDAC cells exhibit heterogeneous morphological phenotypes. **(A)** A representative brightfield image showing Mia-PaCa-2 cells (scale bar 50μm). **(B)** Kernel plot of the top three texture features compared between clusters to visualise the distribution of values within each cluster. **(C)** PCA score plot, after optimised feature selection. These features are available in Supplementary Table 2. **(D)** Representative examples of cells from each cluster (scale bar 50μm). **(E)** Proportions of clusters for each cluster. For the control population: Cluster 1 represents a larger proportion of cells (57.808%), with 16.366% and 25.826% being clusters 2 and 3, respectively. With 100nM adagrasib treatment for 16 hours: A slight drop in cluster 1 cells is identified after Adagrasib (53.144%), with 26.04% and 28.504% for clusters 2 and 3. With 1μM daraxonrasib treatment for 16 hours: A larger drop occurs with daraxonrasib (33.952%), and cluster 2 shrinks further (1.31%). Cluster 3 then represents a larger portion of cells (64.738%) (cells combined from three biological replicates).

**Supplementary Figure 4:**
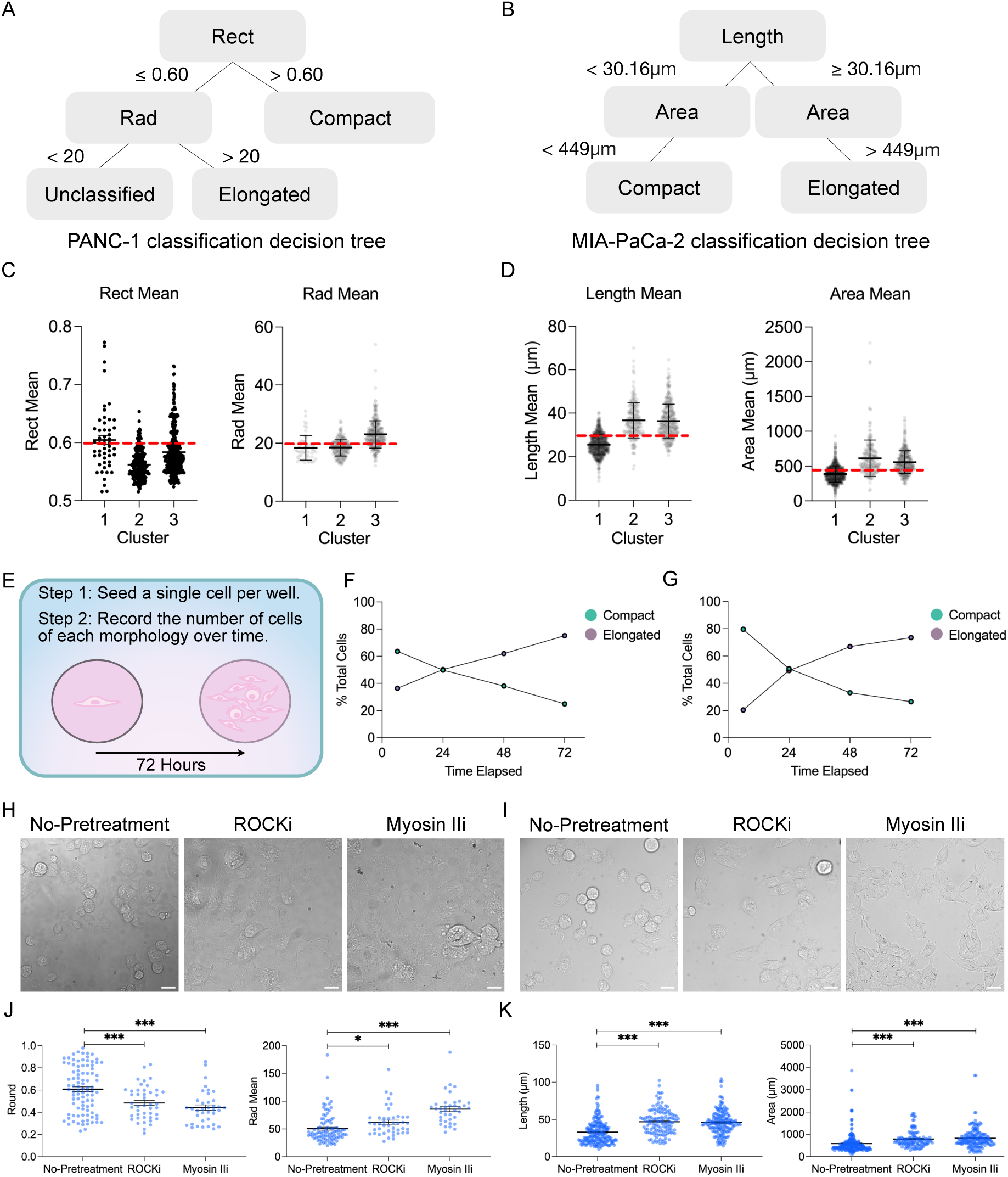
Defining population-wide morphological changes. **(A)** Decision tree used for the classification of PANC-1 cells into compact and elongated groups when defining groups based on a single brightfield image, rather than a time series. The rectangularity (rect) is defined as the elongation of the cell (measured as round in ImageJ), and the radius (rad) is the average distance of the boundary pixels from the centroid. **(B)** Decision tree used for the classification of Mia-PaCa-2 cells into compact and elongated groups when defining groups based on a single brightfield image, rather than a time series. Length is the maximum vertical or horizontal distance across the cell, and area is the number of pixels within the cell. **(C)** Thresholds of features used for the classification of PANC-1 compact and elongated cells. Features were defined from the CellPhePy cell population detailed in Figure 2. **(D)** Thresholds of features used for the classification of Mia-PaCa-2 compact and elongated cells. Features were defined from the CellPhePy cell population. Features were defined from the CellPhePy cell population detailed in Supplementary Figure 3. **(E)** Schematic detailing the method used for seeding and tracking single-cell populations as they expand. **(F)** Changes in the % of PANC-1 cells classified as compact or elongated, over 72 hours, after single cells were seeded on collagen. **(G)** Changes in the % of PANC-1 cells classified as compact or elongated, over 72 hours, after single cells were seeded on collagen. **(H)** Representative images of PANC-1 cells following six hours of treatment with either 5μM H-1152 (ROCKi) or 10μM blebbistatin (Myosin IIi) (scale bar 25µm). **(I)** Representative images of Mia-PaCa-2 cells following six hours of treatment with either 5μM H-1152 (ROCKi) or 10μM blebbistatin (Myosin IIi) (scale bar 25µm). **(J)** Population-level changes in the round and rad mean of PANC-1 cells with no pretreatment and six hours of treatment with either 5μM H-1152 (ROCKi) or 10μM blebbistatin (Myosin IIi). **(K)** Population-level changes in the length and area of Mia-PaCa-2 cells with no pretreatment and six hours of treatment with either 5μM H-1152 (ROCKi) or 10μM blebbistatin (Myosin IIi). For all experiments, three independent replicates are shown with the mean ± SEM. *p<0.05, **p<0.01, ****p<0.0001, one-way ANOVA, Dunn’s multiple comparisons test. For (I) and (J), one replicate is shown, without quantification.

**Supplementary Figure 5:**
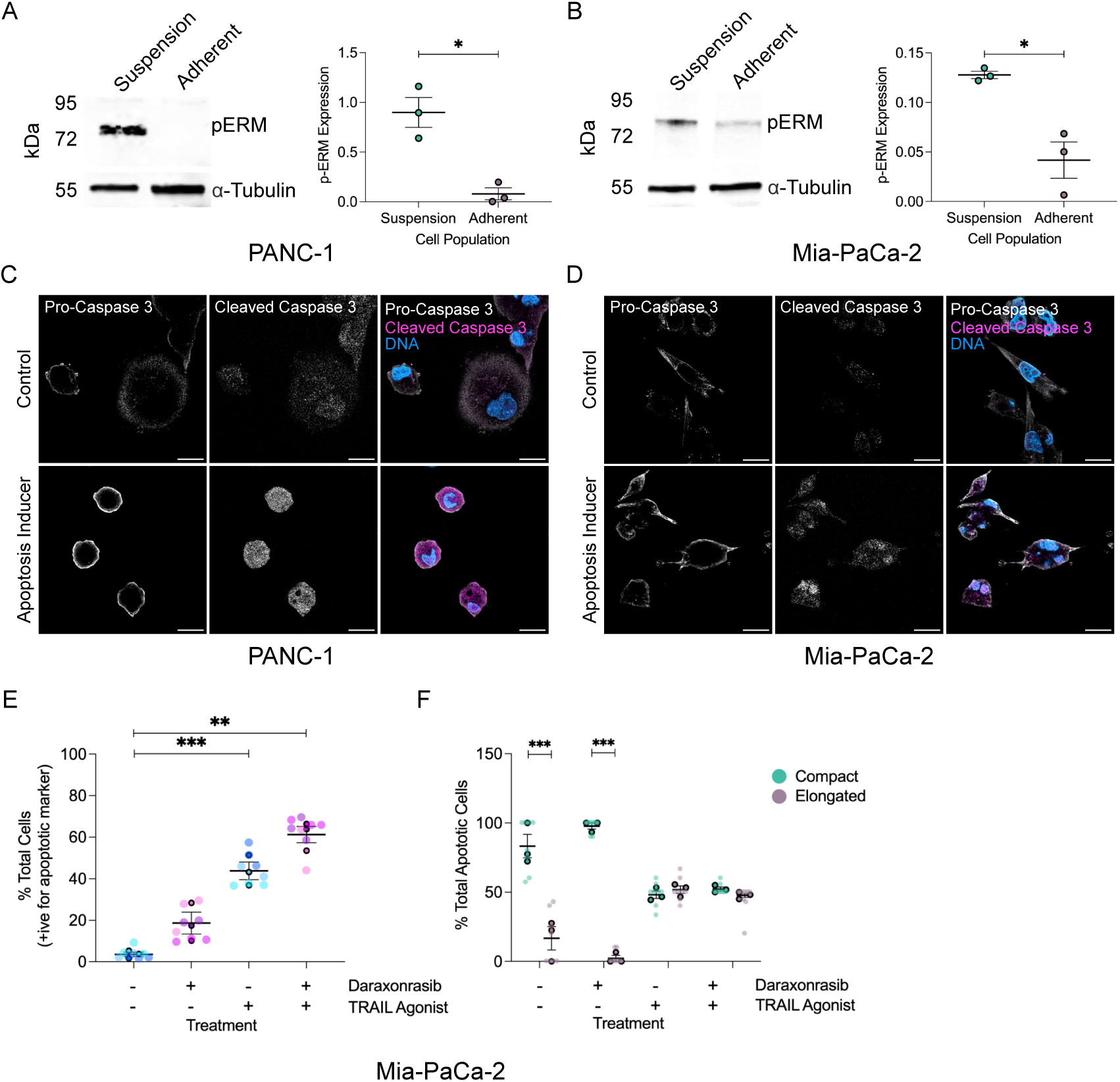
Selective cell death after RAS inhibition is specific to the intrinsic apoptotic pathway. **(A)** Representative western blot showing phosphorylated ERM (pERM) expression levels in PANC-1 cells alongside α-tubulin, with quantification of the expression levels of pERM, normalised to α-tubulin. **(B)** Representative western blot showing pERM expression levels in Mia-PaCa-2 cells alongside α-tubulin, with quantification of the expression levels of pERM, normalised to α-tubulin. **(C)** Immunofluorescent staining of pro-caspase 3, cleaved caspase 3 and DNA (DAPI) in PANC1 cells (scale bar 20μm). Cells were treated with 1μM daraxonrasib and 10μM birinapant (IAP inhibitor) or 10μM staurosporine (apoptosis inducer) for 16 hours before fixation. **(D)** Immunofluorescent staining of pro-caspase 3, cleaved caspase 3 and DNA (DAPI) in Mia-PaCa-2 cells (scale bar 20μm). Cells were treated with 1μM daraxonrasib and 10μM birinapant (IAP inhibitor) or 10μM staurosporine (apoptosis inducer) for 16 hours before fixation. **(E)** The percentage of Mia-PaCa-2 cells at the beginning of the time-lapse experiment undergoing apoptosis (visualised using Apotracker^TM^ Green) over 16 hours of treatment with 1μM daraxonrasib, with and without 5μg/ml conatumab (TRAIL agonist). **(F)** The % of the total apoptotic cells (shown in G) that represent either the compact or elongated cell phenotype. For all experiments, three independent replicates are shown with the mean ± SEM. *p<0.05, **p<0.01, ****p<0.0001, (A&B) unpaired t-test, Welch’s correction, (G) one-way ANOVA, Dunn’s multiple comparisons test, (H) two-way ANOVA, Šídák multiple comparisons test.

**Supplementary Table 1:** Top 40 features included in the PCA analysis for PANC-1 cells.

| **Prinicipal Component 1** | **Feature Name** | **Score** | **Prinicipal Component 2** | **Feature Name** | **Score** |
|---|---|---|---|---|---|
|  | Cooc02Sen_asc | 0.084131 |  | Cooc12Var_mean | 0.188582 |
|  | Cooc02Sen_des | -0.084006 |  | Cooc12Pro_mean | 0.179743 |
|  | Cooc12Sen_asc | 0.083845 |  | Cooc01Var_mean | 0.178333 |
|  | Cooc12Sen_des | -0.083786 |  | Cooc02Var_mean | 0.176076 |
|  | Cooc01Sen_asc | 0.083554 |  | Cooc02Pro_mean | 0.172987 |
|  | Cooc01Sen_des | -0.083396 |  | Cooc01Var_l2_des | -0.170569 |
|  | Cooc02ASM_des | -0.082119 |  | Cooc01Pro_mean | 0.169472 |
|  | Cooc02ASM_asc | 0.082117 |  | Cooc01Ent_mean | 0.165383 |
|  | Cooc01ASM_asc | 0.081741 |  | Cooc12Var_l2_des | -0.163407 |
|  | Cooc12ASM_asc | 0.081689 |  | Cooc01Sen_mean | 0.159184 |
|  | Cooc12ASM_des | -0.081569 |  | Cooc01Var_l2_max | 0.155893 |
|  | Cooc01ASM_des | -0.081464 |  | Cooc02Sen_mean | 0.154775 |
|  | Cooc01f13_asc | 0.080767 |  | Cooc02Ent_mean | 0.154554 |
|  | Cooc01f13_des | -0.080631 |  | Cooc12Sen_mean | 0.151595 |
|  | Cooc02Ent_asc | 0.080036 |  | Cooc12Ent_mean | 0.149339 |
|  | Cooc02Ent_des | -0.080008 |  | FOsd_l2_asc | 0.140491 |
|  | FOskew_des | -0.079444 |  | FOsd_l2_des | -0.139339 |
|  | Cooc12Ent_des | -0.079387 |  | Cooc01ASM_mean | -0.139271 |
|  | Cooc02ASM_std | 0.079365 |  | FOsd_des | -0.139265 |
|  | FOskew_asc | 0.079364 |  | FOsd_asc | 0.138583 |
|  | Cooc12Ent_asc | 0.079242 |  | FOsd_l3_des | -0.130129 |
|  | Cooc01ASM_std | 0.079060 |  | FOsd_l2_max | 0.126684 |
|  | Cooc01ASM_l2_asc | 0.078828 |  | Cooc02ASM_mean | -0.124491 |
|  | Cooc02ASM_l2_des | -0.078774 |  | Cooc12ASM_mean | -0.122354 |
|  | Cooc12ASM_std | 0.078644 |  | Cooc12IDM_des | 0.104090 |
|  | Cooc01Ent_asc | 0.078616 |  | Cooc02IDM_des | 0.104012 |
|  | Cooc12ASM_l2_asc | 0.078537 |  | Cooc12IDM_asc | -0.103348 |
|  | Cooc01Ent_des | -0.078442 |  | Cooc02IDM_asc | -0.102440 |
|  | Cooc02ASM_max | 0.078338 |  | Cooc01ASM_l1_des | 0.100082 |
|  | Cooc01ASM_l2_des | -0.078303 |  | Cooc01IDM_max | -0.093024 |
|  | Cooc12ASM_l2_des | -0.077800 |  | Cooc02IDM_max | -0.088788 |
|  | Cooc02ASM_l2_asc | 0.077711 |  | FOmean_l2_max | 0.087236 |
|  | Cooc01ASM_max | 0.077679 |  | Cooc12IDM_max | -0.087056 |
|  | Cooc12ASM_max | 0.077355 |  | Cooc02ASM_l1_des | 0.084642 |
|  | Cooc01Sen_l2_asc | 0.076604 |  | FOmean_l3_asc | 0.081632 |
|  | Cooc01f13_l2_asc | 0.076594 |  | Cooc02f13_l2_max | 0.081191 |
|  | Cooc02f13_des | -0.076588 |  | Cooc12ASM_l1_des | 0.080884 |
|  | Cooc02Sen_l2_asc | 0.076585 |  | Cooc02IDM_std | -0.079978 |
|  | Cooc02f13_asc | 0.076455 |  | Cooc01f13_l1_asc | -0.079052 |
|  | Cooc12f13_des | -0.076144 |  | Cooc01ASM_l1_asc | -0.077178 |

**Supplementary Table 2:** Top 40 features included in the PCA analysis for Mia-PaCa-2 cells.

| **Prinicipal Component 1** | **Feature Name** | **Score** | **Prinicipal Component 2** | **Feature Name** | **Score** |
|---|---|---|---|---|---|
|  | Cooc02Sen_mean | 0.094755 |  | IQ2_asc | 0.137141 |
|  | Cooc12Sen_mean | 0.094431 |  | IQ1_asc | 0.137125 |
|  | Cooc01Sen_mean | 0.091866 |  | IQ1_des | -0.137081 |
|  | Cooc01f13_mean | 0.091824 |  | IQ2_des | -0.137005 |
|  | Cooc01ASM_mean | -0.091001 |  | IQ3_asc | 0.136325 |
|  | Cooc12Ent_mean | 0.090680 |  | IQ3_des | -0.136076 |
|  | Cooc02Ent_mean | 0.090598 |  | IQ4_asc | 0.135303 |
|  | Cooc02ASM_mean | -0.090143 |  | IQ4_des | -0.134933 |
|  | Cooc12ASM_mean | -0.088819 |  | IQ5_asc | 0.134319 |
|  | Cooc01ASM_max | -0.088527 |  | IQ5_des | -0.133931 |
|  | Cooc02Sen_max | 0.088425 |  | IQ6_asc | 0.132706 |
|  | Cooc12Cor_mean | 0.088243 |  | IQ6_des | -0.132515 |
|  | Cooc12Sen_max | 0.088093 |  | IQ1_l1_des | -0.129601 |
|  | Cooc01Ent_mean | 0.087904 |  | IQ7_asc | 0.129499 |
|  | Cooc02ASM_max | -0.087077 |  | IQ7_des | -0.129470 |
|  | Cooc02ASM_des | 0.086622 |  | IQ2_l1_des | -0.129284 |
|  | Cooc01Sen_max | 0.086408 |  | IQ3_l1_des | -0.128553 |
|  | Cooc12Cor_asc | -0.086109 |  | IQ4_l1_des | -0.127463 |
|  | Cooc01ASM_des | 0.085935 |  | IQ5_l1_des | -0.126834 |
|  | Cooc12Cor_des | 0.085926 |  | IQ1_l1_asc | 0.125652 |
|  | Cooc12f13_mean | 0.085906 |  | IQ6_l1_des | -0.125429 |
|  | Cooc02ASM_asc | -0.085786 |  | IQ7_l1_des | -0.123253 |
|  | Cooc01Cor_mean | 0.085630 |  | VfC_asc | 0.122480 |
|  | Cooc01f13_max | 0.085389 |  | IQ8_asc | 0.121949 |
|  | Cooc01Cor_max | 0.085149 |  | IQ8_des | -0.121806 |
|  | Cooc01ASM_asc | -0.084906 |  | VfC_des | -0.121777 |
|  | Len_mean | -0.084842 |  | VfC_l1_des | -0.119331 |
|  | Cooc12ASM_max | -0.084614 |  | IQ8_l1_des | -0.117124 |
|  | Cooc12Cor_std | -0.084483 |  | VfC_l1_asc | 0.114037 |
|  | Cooc12ASM_des | 0.084275 |  | VfC_l2_asc | 0.112674 |
|  | IQ5_mean | -0.084189 |  | VfC_std | 0.105531 |
|  | IQ4_mean | -0.084166 |  | Rect_max | 0.105055 |
|  | IQ6_mean | -0.084012 |  | VfC_l2_des | -0.103243 |
|  | Cooc02Ent_max | 0.083962 |  | VfC_l3_des | -0.099329 |
|  | IQ3_mean | -0.083927 |  | VfC_max | 0.097048 |
|  | Cooc02Cor_asc | -0.083785 |  | IQ2_max | 0.092207 |
|  | Cooc02f13_mean | 0.083769 |  | IQ3_max | 0.091800 |
|  | Cooc02Cor_des | 0.083684 |  | IQ1_max | 0.091629 |
|  | poly1_mean | -0.083624 |  | IQ4_max | 0.091218 |
|  | Cooc12Ent_max | 0.083543 |  | IQ5_max | 0.090483 |

## Notes

### Competing Interest Statement

The authors have declared no competing interest.

